# Moisture and pH govern methane oxidation and nitrous oxide emission in compost biofiltration

**DOI:** 10.64898/2026.12.21.775855

**Authors:** Johannes Ali, Camila González, Verónica Román-Reyna, Juliana Vasco-Correa

## Abstract

Methane biofilters provide a biological approach for reducing methane emissions from dilute sources, but operating conditions that improve methane oxidation may also alter nitrogen cycling and influence nitrous oxide production. This study evaluated how compost moisture and pH influence methane oxidation, nitrous oxide accumulation, methanotroph communities, and functional gene abundances. Compost was incubated at three moisture contents and three initial pH conditions plus an unbuffered control, and was given six sequential methane injections while gas concentrations were monitored, and shotgun metagenomics characterized microbial responses. Methane oxidation was slower at 46% moisture than at 55% and 65%, with no further gain above 55%, whereas nitrous oxide accumulation increased sharply only at 65%. Expressed in CO_2_ equivalents, nitrous oxide offset 8% of the methane oxidized at 46% moisture, 6% at 55%, and 18% at 65%. Acidic conditions slowed methane oxidation and sustained the highest nitrous oxide accumulation, with pH 5.2 showing the clearest separation from the other pH treatments. Methanotroph relative abundance ranged from 2.1% to 3.9% across moisture treatments without significant differences, although whole-community composition differed significantly among them. In contrast, pH significantly influenced methanotroph community composition. Normalized abundances of the methane oxidation gene *pmoA* and the ammonia oxidation gene *amoA* increased with moisture, and *Methylocaldum* was the only methanotroph among the 15 most abundant genera in either experiment. These findings show that moisture and pH shape methane biofiltration through distinct gas-phase and microbial responses, and that intermediate moisture supported efficient methane oxidation while limiting the nitrous oxide penalty.

**IMPORTANCE:** Methane emitted in ventilated air streams and open handling systems is too dilute to burn or to recover as energy, and biological oxidation with compost biofilters is one of the few treatment options that works at these concentrations. Compost biofilters are usually evaluated on methane removal alone. This work shows that compost with a higher moisture content removed methane more rapidly but also produced more nitrous oxide, another greenhouse gas, so a biofilter operated for maximum methane removal can give back part of the mitigation it achieves. pH acts differently, with near-neutral conditions favoring methane oxidation and limiting nitrous oxide at the same time. Methane removal alone can therefore overstate the climate benefit of compost biofilters, and moisture and pH are key operational levers for managing the net greenhouse gas balance of biofilters.

## INTRODUCTION

Methane is a potent greenhouse gas with strong near-term climate impacts and is emitted from a wide range of anthropogenic sources, including agriculture, waste management, and energy systems (1, 2). A substantial fraction of these emissions occurs in ventilated air streams and open handling systems, where methane concentrations are typically below flammability limits and too dilute for practical energy recovery or conventional thermal abatement (3–6). As a result, mitigation options that operate effectively at low methane concentrations are needed to reduce greenhouse gas emissions.

Biofiltration is a promising approach for treating dilute methane streams. In methane biofilters, methanotrophic bacteria oxidize methane to carbon dioxide within a porous packing material that provides surface area, moisture retention, and habitat for microbial growth (7, 8). Compost-based media are especially practical because they are low-cost, widely available, and can serve as both packing material and microbial inoculum (7). However, methane biofilters often show variable performance (7) and may produce undesirable secondary emissions such as nitrous oxide (9). Given that nitrous oxide has a 100-year global warming potential approximately 273 times that of carbon dioxide (10), even relatively small emissions could significantly counteract the climate benefits of methane oxidation.

Two operational factors, moisture content and pH, are repeatedly identified as key determinants of biofilter function because they regulate gas transport and microbial activity (7, 11, 12). Moisture is essential to sustain active biofilms and solute transport, yet excessive water can reduce gas-filled pore space, limit oxygen and methane diffusion, and promote anaerobic microsites, as shown in landfill cover soils and biofilters (11–14). These transport limitations can suppress methane oxidation (13, 14) and may also create conditions favorable for nitrogen transformations associated with nitrous oxide formation (15, 16). In parallel, pH influences microbial activity, community structure, and metabolic processes by affecting enzyme function and cellular homeostasis (17, 18). In compost methane biofilter medium, methane oxidation was fastest near neutral pH and was inhibited under acidic conditions regardless of moisture content (12). pH also affects nitrous oxide emissions from nitrifying and denitrifying bacteria in soils (19).

Methanotrophs nevertheless inhabit ecosystems with a wide range of pH, from acidic thermal mud pots to alkaline volcanic mud (18), so assessing biofilter performance beyond the native pH of compost can reveal how pH shifts influence methane oxidation. Methane oxidation interacts with nitrogen cycling, since methane monooxygenase can co-oxidize ammonia, and some methanotrophs carry nitrifying and denitrifying pathways that release nitrogen oxides (20). Furthermore, methane-derived carbon can support denitrifying microorganisms in oxygen-limited microsites (21). Compost can also produce nitrous oxide without methane, because nitrous oxide is generated during composting and this may continue once the compost is used as a methane oxidation medium (9). Therefore, evaluating methane biofilters requires considering not only methane oxidation but also nitrogen transformations that may contribute to undesirable nitrous oxide formation.

While methane biofiltration has been examined across a range of experimental settings (7), fewer studies have linked discrete moisture and pH regimes to methane oxidation, nitrous oxide formation, and methanotroph community structure. The effects of moisture and acidic pH on methane oxidation rates have been tested directly (12), and field measurements indicate that nitrous oxide is a minor term in functioning compost biocovers (9). However, neither study examined how moisture and pH change nitrous oxide formation alongside methane oxidation and the abundance of targeted methane- and nitrogen-cycling genes within the same compost-based system. This limits the ability to identify biofilter operating conditions that improve net greenhouse gas mitigation rather than methane removal alone.

Here, we evaluate how moisture and pH affect methane oxidation, nitrous oxide accumulation, and microbial community responses in compost biofilter medium, using batch bottle incubations that received sequential methane injections. Specifically, we quantify how initial moisture content and pH, tested in separate experiments, affect methane depletion and nitrous oxide accumulation, and relate these gas-phase responses to methanotroph community composition and the abundance of methane oxidation, nitrification, and denitrification genes. By explicitly considering both methane removal and nitrous oxide accumulation, this work aims to identify trade-offs in moisture and pH management for compost biofilters treating dilute methane.

## RESULTS

### Increasing moisture content enhances methane oxidation and promotes nitrous oxide emissions

Methane oxidation activity varied among three initial moisture levels across sequential methane injection cycles (Fig. 1; Fig. S1). During the first methane injection cycle, methane depletion was slowest at 46% moisture, with concentrations remaining near the initial level for a lag period of over 70 h, before declining to near zero around 130 h. Methane declined more rapidly at higher initial moisture, with near-complete depletion observed by approximately 100–120 h at 55% moisture and by approximately 70 h at 65% moisture. Because gas concentrations were measured at discrete sampling intervals, these times represent the first observations of near-complete methane depletion rather than exact depletion times. Methane oxidation rates were significantly lower at 46% than at 55% moisture (Dunn’s test, *p* = 0.0002) and 65% moisture (Dunn’s test, *p* = 0.0275), whereas the 55% and 65% treatments did not differ significantly (Dunn’s test, *p* = 0.1684) (Tables S1 and S2).

**Figure 1.**
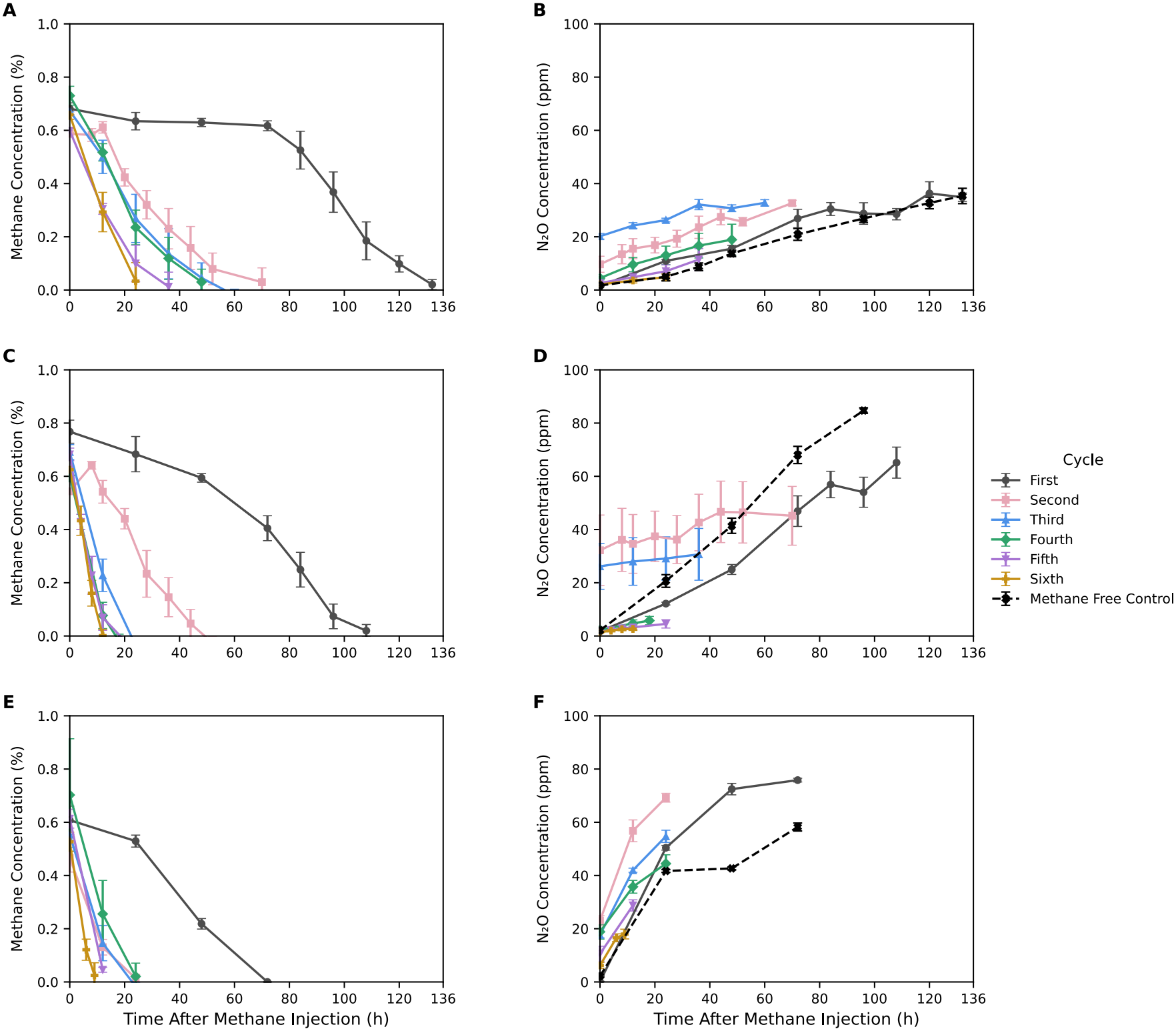
Methane depletion and nitrous oxide accumulation during sequential methane injection cycles with compost at different moisture contents. Methane concentrations (A, C, E) and nitrous oxide concentrations (B, D, F) were monitored over time in compost bottle incubations maintained at 46% (A, B), 55% (C, D), or 65% (E, F) moisture. Colored lines represent the first through sixth sequential methane injection cycles, while the dashed black line represents the methane-free control, which was monitored for one cycle and was included to assess endogenous methane production by the compost in the absence of methane amendment. No methane was detected in the control bottles, so they appear only in the nitrous oxide panels. Points represent mean concentrations, and error bars indicate standard error among replicate bottles.

Sequential methane injection cycles resulted in faster methane depletion after the first injection cycle, suggesting stimulation of methane-oxidizing activity following sequential methane availability. In the 46% moisture treatment, the second through sixth methane injection cycles were removed more rapidly than the first methane injection, but depletion remained slower than in the higher-moisture treatments. The 55% treatment showed accelerated methane depletion after the first injection cycle, and later methane injections were depleted within approximately 10–50 h. The 65% treatment also showed rapid depletion during later cycles, with most methane injections depleted within approximately 10–25 h.

Nitrous oxide accumulation also differed among moisture treatments (Fig. 1). At 46% moisture, nitrous oxide concentrations increased gradually and remained below approximately 30 ppm during the measured period. Greater accumulation occurred at 55% moisture, where nitrous oxide reached approximately 55–60 ppm during the first methane injection cycle, while the 65% moisture treatment showed the highest concentrations, reaching approximately 75–80 ppm. Nitrous oxide production rates were significantly higher at 65% moisture than at both 46% moisture (Dunn’s test, *Z* = −4.7779, *p* = 1.77 × 10⁻⁶) and 55% moisture (Dunn’s test, *Z* = −5.5195, *p* = 3.99 × 10⁻⁸), whereas no significant difference was observed between the 46% and 55% moisture treatments (Dunn’s test, *Z* = 0.7415, *p* = 0.4583; Tables S3 and S4). Nitrous oxide also accumulated in the methane-free controls during the single cycle in which they were monitored, indicating that background nitrogen transformations within the compost contributed to nitrous oxide formation independently of methane amendment.

### pH altered methane oxidation and nitrous oxide accumulation dynamics

Methane depletion occurred across all pH treatments (5.2, 6.8, 7.8, and unbuffered) but differed among treatments (Fig. 2). The unbuffered treatment was included to assess whether buffer addition itself influenced methane oxidation independently of pH adjustment. During the first methane injection cycle, methane removal was slower than during later cycles in all treatments, indicating an initial lag before increased methane oxidation activity. The pH 5.2 treatment showed the longest first-cycle methane persistence, with methane remaining detectable until approximately 120 h. Methane was depleted more rapidly in the pH 6.8, pH 7.8, and unbuffered treatments, where first-cycle methane approached zero by approximately 80 h. Methane oxidation differed significantly between pH 5.2 and pH 6.8 (Dunn’s test, *p* = 0.0217) and between pH 5.2 and the unbuffered treatment (Dunn’s test, *p* = 0.0042). The difference between pH 7.8 and the unbuffered treatment approached, but did not reach, statistical significance (*p* = 0.0511). The remaining pairwise comparisons were not statistically significant (Dunn’s test, *p* ≥ 0.1698) (Tables S5 and S6). After the first methane injection cycle, subsequent methane injections were removed more rapidly across all treatments, with most later methane injections depleted within approximately 10 to 25 h.

**Figure 2.**
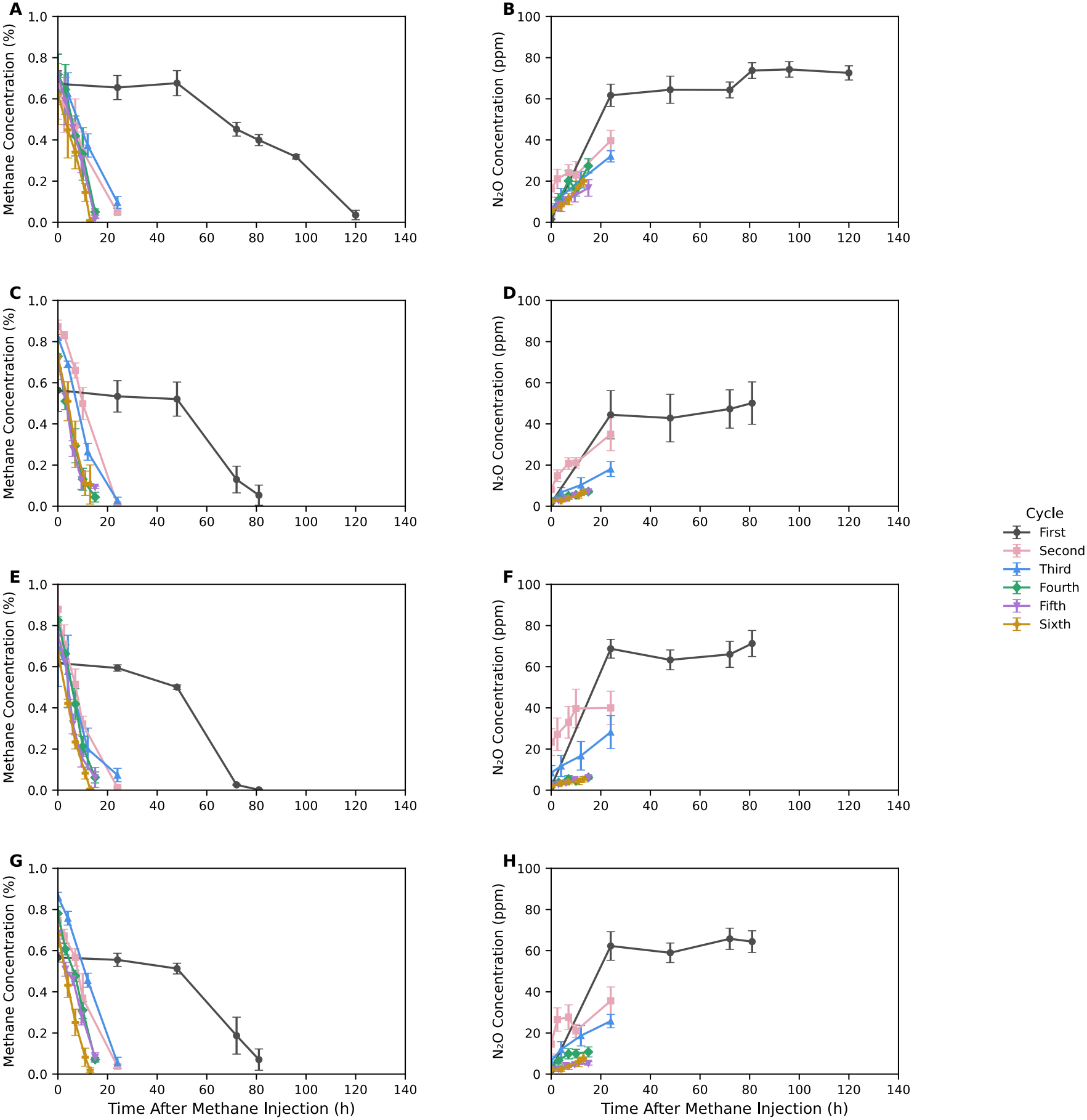
Methane depletion and nitrous oxide accumulation during sequential methane injection cycles with compost under different pH conditions. Methane concentrations (A, C, E, G) and nitrous oxide concentrations (B, D, F, H) were monitored over time in compost bottle incubations maintained at pH 5.2 (A, B), pH 6.8 (C, D), pH 7.8 (G, H), or amended with water without pH adjustment (E, F). Colored lines represent sequential methane injection cycles. Methane-free controls were not included, as the preceding moisture experiment established that the compost did not produce methane and that nitrous oxide production was independent of methane presence. Points represent mean concentrations, and error bars indicate standard error among replicate bottles.

Nitrous oxide accumulated in all pH treatments during methane-amended incubations (Fig. 2). During the first methane injection cycle, nitrous oxide concentrations increased steadily and reached approximately 60 to 75 ppm by the end of the measured period. Later methane injection cycles produced smaller increases over shorter time intervals and generally remained below first-cycle accumulation. Nitrous oxide responses differed significantly between pH 5.2 and pH 6.8 (Dunn’s test, *p* = 0.0007), between pH 5.2 and pH 7.8 (Dunn’s test, *p* = 0.0118), and between pH 5.2 and the unbuffered treatment (Dunn’s test, *p* = 0.0016), whereas the remaining pairwise comparisons were not statistically significant (Dunn’s test, *p* ≥ 0.3853) (Tables S7 and S8). Thus, the pH 5.2 treatment showed the clearest statistical separation from the other pH treatments.

To compare the two gases on a common basis, the nitrous oxide accumulated was expressed as a percentage of the methane oxidized, in CO_2_ equivalents on a 100-year basis. Over the six cycles this offset was 8% at 46% moisture, 6% at 55%, and 18% at 65% (Table S9). In the pH experiment it was 12% at pH 5.2 and 7% to 8% in the other treatments. The offset was largest in the first cycle, at 19% to 35%, and declined to 3% or less by the sixth cycle, except at 65% moisture and at pH 5.2, where it remained near 7%.

### Methanotroph relative abundance and community composition differed across moisture and pH treatments

To determine whether the observed gas responses were accompanied by shifts in methane-oxidizing taxa, methanotroph relative abundance and microbial community composition were compared across moisture and pH treatments. Methanotrophs represented a relatively small fraction of the total microbial community, ranging from approximately 1.2% to 5.7% of classified reads across methane-amended samples (Fig. 3A and B). *Methylocaldum* was the only methanotroph among the 15 most abundant genera in either experiment (Figs. S2 and S3). Many of the most abundant genera belonged to the phylum Actinomycetota, including *Streptomyces*, *Nocardioides*, *Micromonospora*, and *Pseudonocardia*.

**Figure 3.**
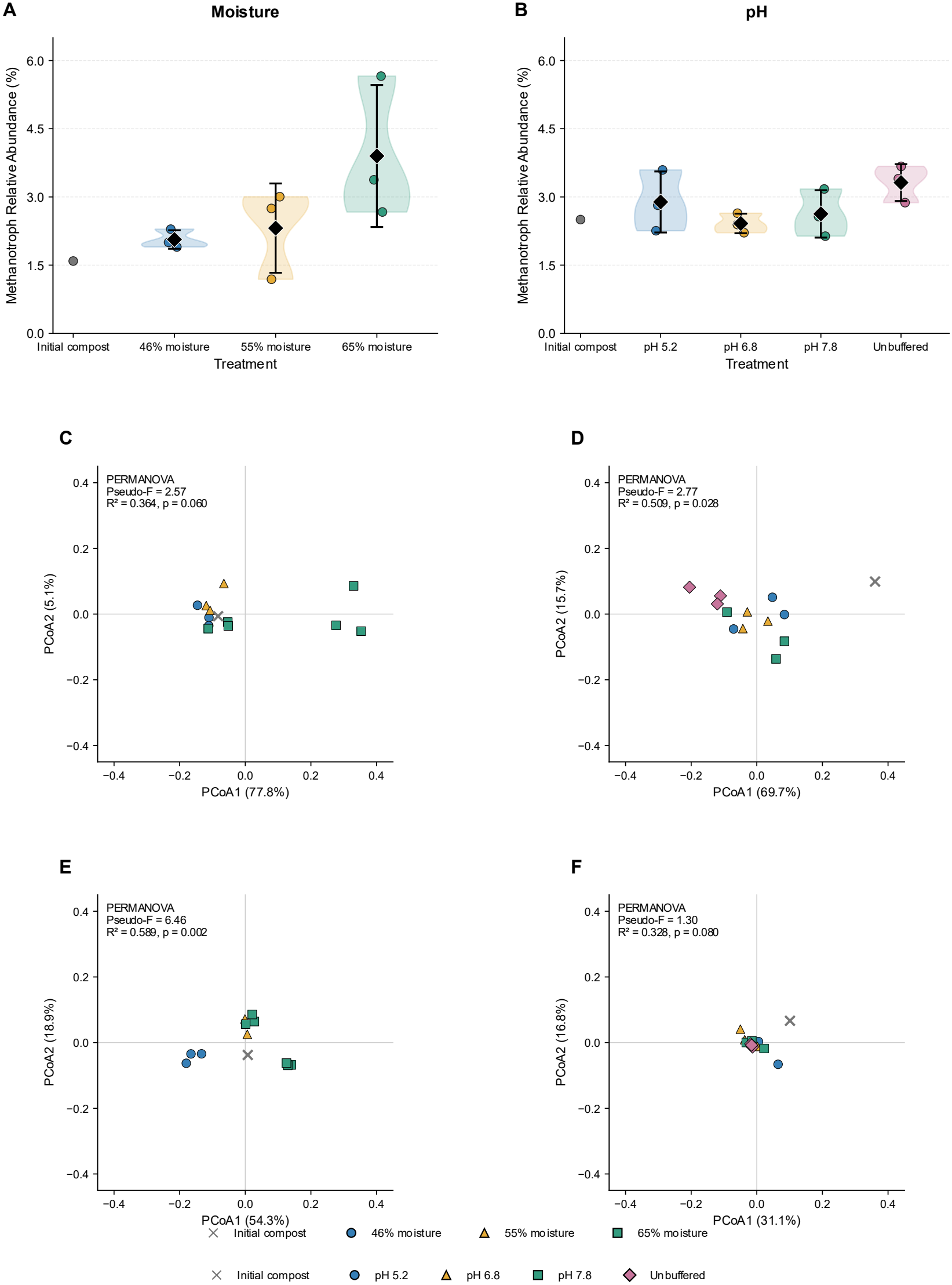
Methanotroph relative abundance and microbial community composition under different compost moisture and pH conditions. Methanotroph relative abundance and microbial community composition were evaluated across moisture (left column) and pH (right column) treatments. (A, B) Methanotroph relative abundance, expressed as a percentage of total classified reads, under different moisture (A) and pH (B) conditions. Violin plots illustrate the distribution of biological replicates (n = 3), colored points represent individual samples, black diamonds indicate treatment means, and error bars represent ± standard deviation. Initial compost samples are shown as individual gray points. (C, D) Principal coordinate analysis (PCoA) of methanotroph community composition based on Bray–Curtis dissimilarity for moisture (C) and pH (D) treatments. (E, F) PCoA of the whole microbial community based on Bray–Curtis dissimilarity for moisture (E) and pH (F) treatments. Colors and symbols distinguish treatments, while gray crosses represent initial compost samples. Percentages on the axes indicate the variation represented by each principal coordinate. Permutational multivariate analysis of variance (PERMANOVA; 9,999 permutations) was used to assess differences in community composition among treatments, excluding initial compost controls. PERMANOVA pseudo-F, R², and p-values are displayed within each ordination panel. All PCoA panels are presented using identical axis limits and equal coordinate scaling to facilitate visual comparison.

Methanotroph relative abundance, estimated from Kraken2 and Bracken classifications, generally increased with moisture among the methane-amended treatments (Fig. 3A, Table S10). The initial compost contained approximately 1.59% methanotroph relative abundance. Among the methane-amended treatments, methanotroph relative abundance was lowest at 46% moisture (2.06%), followed by 55% (2.31%) and 65% moisture (3.90%). Although these results indicated a numerical increase in methanotroph relative abundance with increasing moisture, differences among treatments were not statistically significant (Kruskal–Wallis, *p* = 0.148). The highest individual methanotroph relative abundance was observed at 65% moisture, reaching approximately 5.66% of classified reads.

The increase in methanotroph relative abundance with moisture broadly corresponded to the observed methane oxidation response. However, differences emerged between the 55% and 65% moisture treatments. Although methanotroph relative abundance tended to be higher at 65% moisture, methane oxidation rate constants were generally higher at 55% moisture. This difference in methane oxidation rates was not statistically significant (Dunn’s test, *p* = 0.1684; Table S1). These findings suggest that methanotroph relative abundance alone may not fully explain variation in methane oxidation activity, as differences in microbial activity, community composition, or environmental conditions may also influence methane depletion.

Methanotroph relative abundance also varied across the pH experiment but did not differ significantly among treatments (Kruskal–Wallis, *p* = 0.183) (Fig. 3B). The initial compost contained approximately 2.50% methanotroph relative abundance, whereas the mean relative abundance in the methane-amended treatments ranged from approximately 2.42% to 3.32%. Mean methanotroph relative abundance was 2.89% at pH 5.2, 2.42% at pH 6.8, and 2.63% at pH 7.8. The unbuffered treatment showed the highest mean relative abundance at approximately 3.32%. The unbuffered treatment had a pH of approximately 6.8, allowing comparison with the buffered neutral treatment to assess potential effects of buffer addition independently of the initial pH. Although the difference was not statistically significant, the higher mean methanotroph relative abundance in the unbuffered treatment suggests a possible influence of phosphate buffer addition on methanotroph representation within the microbial community (Table S11).

While relative abundance provided an estimate of the overall representation of methanotrophs within the microbial community, it did not capture differences in the composition of individual methanotroph taxa. Principal coordinates analysis (PCoA) based on Bray–Curtis dissimilarity was therefore used to investigate treatment-associated changes in methanotroph community composition (Fig. 3C and D). Methanotroph community composition showed treatment-associated variation across moisture conditions, although the overall difference did not reach statistical significance (PERMANOVA, pseudo-*F* = 2.57, R² = 0.364, *p* = 0.060) (Fig. 3C). The first two PCoA axes accounted for 82.9% of the ordination variation, with PCoA1 explaining 77.8% and PCoA2 explaining 5.1%. Samples from the 46% moisture treatment generally occupied a different region of the ordination from those at 55% and 65% moisture, while the two higher-moisture treatments showed greater overlap. These patterns suggest possible moisture-associated differences in methanotroph community composition, although the PERMANOVA results do not provide sufficient evidence to establish statistically significant treatment effects.

In contrast, methanotroph community composition differed significantly among pH treatments (PERMANOVA, pseudo-*F* = 2.77, R² = 0.509, *p* = 0.028) (Fig. 3D), despite the absence of significant differences in overall methanotroph relative abundance. The first two PCoA axes accounted for 85.4% of the ordination variation, with PCoA1 explaining 69.7% and PCoA2 explaining 15.7%. The initial compost was positioned separately from several methane-amended samples, while the pH treatments exhibited varying degrees of overlap. These findings indicate that pH conditions were associated with differences in methanotroph community composition, even though the overall proportion of methanotrophs within the microbial community remained relatively similar across treatments.

To evaluate whether these treatment-associated patterns extended beyond methanotrophs, whole-community composition was also examined using Bray–Curtis PCoA (Fig. 3E and F). Whole-community composition differed significantly among moisture treatments (PERMANOVA, pseudo-*F* = 6.46, R² = 0.589, *p* = 0.002), indicating that moisture influenced broader microbial community structure. In contrast, whole-community composition did not differ significantly among pH treatments (PERMANOVA, pseudo-*F* = 1.30, R² = 0.328, *p* = 0.080). Together, these results suggest that moisture had a more pronounced effect on overall microbial community composition, whereas pH was associated with significant shifts in methanotroph community composition without corresponding significant changes in total methanotroph relative abundance or whole-community composition.

### Moisture and pH treatments shifted methanotroph community composition

For genus-level fold-change analysis, 18 methanotroph genera were retained from the taxonomic classification results based on their reported methane-oxidizing capabilities. Species-level Bracken-estimated reads were aggregated by genus and normalized to the total classified species-level reads within each sample. Log₂ fold changes were calculated by comparing mean genus-level relative abundances across three biological replicates per treatment with the corresponding initial compost sample (Figs. 4 and 5). A log₂ fold-change threshold of ±1 was used to identify increases or decreases of at least twofold.

**Figure 4.**
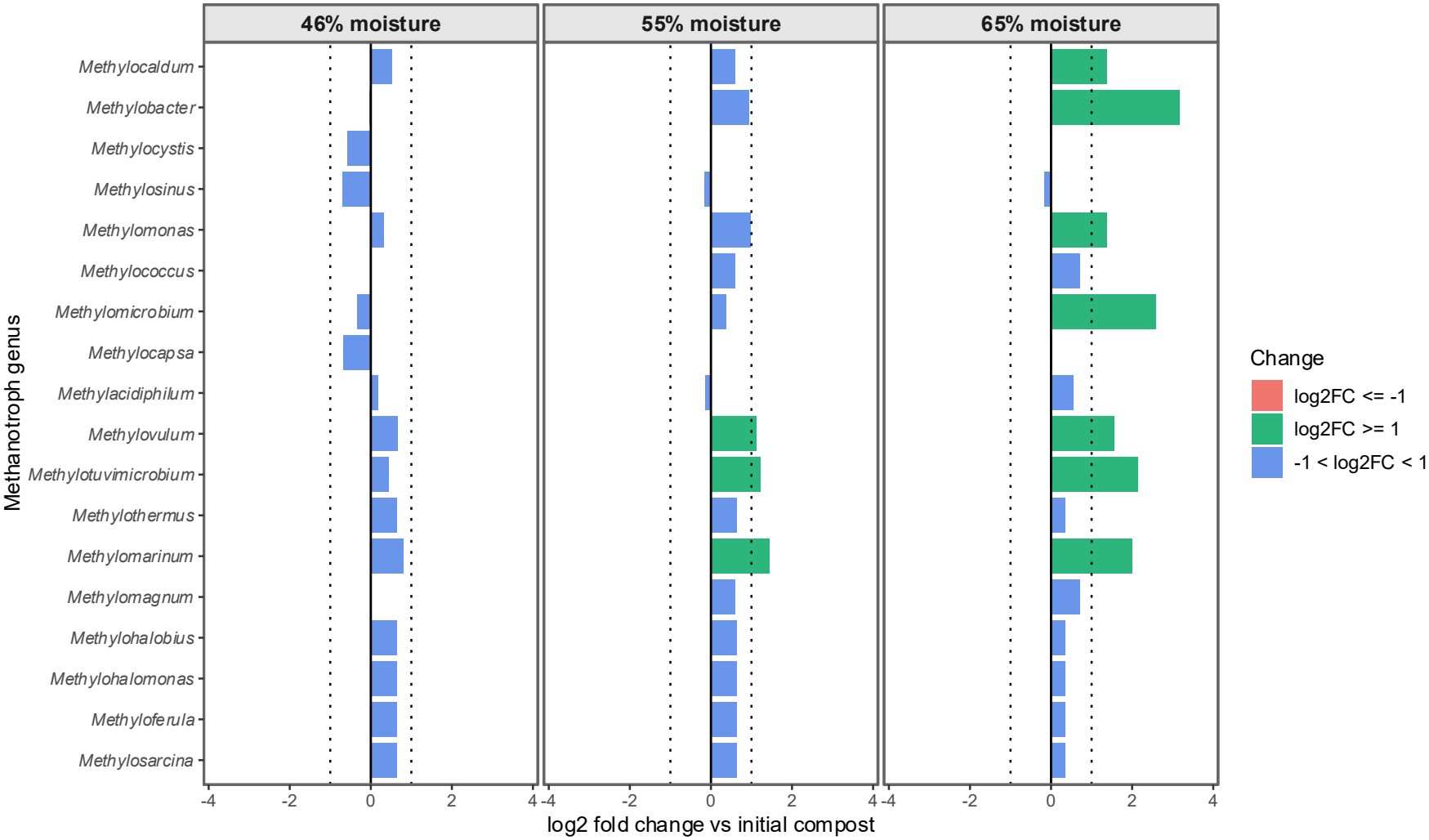
Log2 fold changes in methanotroph genera under different compost moisture conditions relative to the initial compost. Log₂ fold changes in the relative abundance of 18 selected methanotroph genera are shown for the 46%, 55%, and 65% moisture treatments relative to initial compost. Relative abundances were calculated from species-level Bracken-estimated reads aggregated to the genus level and normalized to total classified species-level reads within each sample. Fold changes were calculated using the mean relative abundance of three biological replicates per treatment (n = 3) relative to the initial compost reference. Positive values indicate enrichment, whereas negative values indicate depletion relative to initial compost. Green bars represent increases of at least twofold (log₂FC ≥ 1), red bars indicate decreases of at least twofold (log₂FC ≤ −1), and blue bars indicate changes of less than twofold in either direction (−1 < log₂FC < 1). The solid vertical line indicates no change (log₂FC = 0), while dotted lines mark the ±1 log₂ fold-change thresholds.

**Figure 5.**
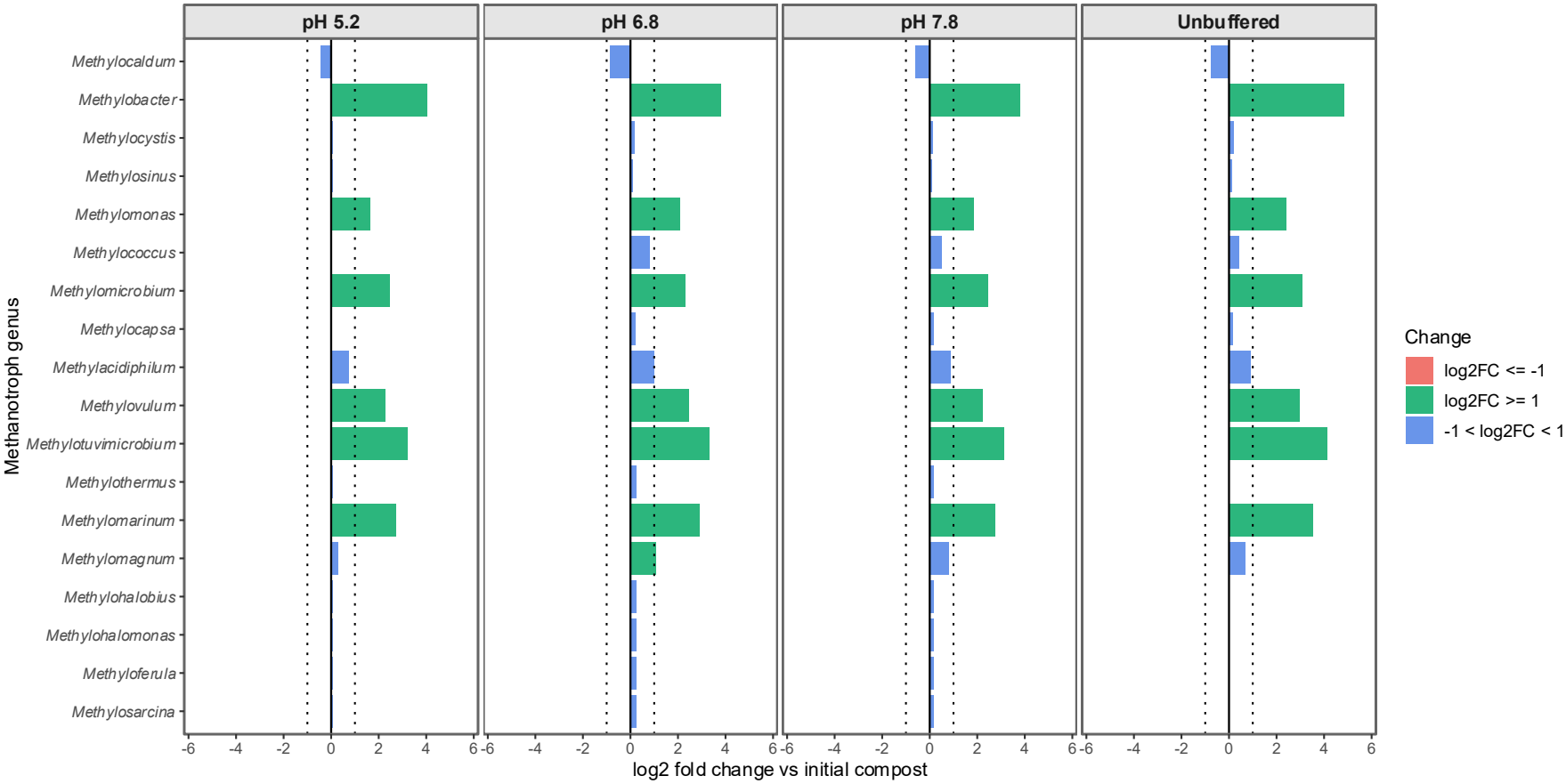
Log2 fold changes in methanotroph genera under different pH conditions relative to the initial compost. Log₂ fold changes in the relative abundance of 18 selected methanotroph genera are shown for the pH 5.2, pH 6.8, pH 7.8, and unbuffered treatments relative to initial compost. Relative abundances were calculated from species-level Bracken-estimated reads aggregated to the genus level and normalized to total classified species-level reads within each sample. Fold changes were calculated using the mean relative abundance of three biological replicates per treatment (n = 3) relative to the initial compost reference. Positive values indicate enrichment, whereas negative values indicate depletion relative to initial compost. Green bars indicate increases of at least twofold (log₂FC ≥ 1), red bars indicate decreases of at least twofold (log₂FC ≤ −1), and blue bars indicate changes of less than twofold in either direction (−1 < log₂FC < 1). The solid vertical line represents no change (log₂FC = 0), while dotted lines indicate the ±1 log₂ fold-change thresholds.

Across the moisture experiment, several methanotroph genera exhibited progressively greater enrichment with increasing moisture content, with the strongest positive changes generally observed at 65% moisture (Fig. 4). At 46% moisture, none of the 18 genera exceeded an absolute log₂ fold-change threshold of 1 relative to initial compost, indicating relatively limited changes in genus-level representation. At 55% moisture, three genera, *Methylovulum*, *Methylotuvimicrobium*, and *Methylomarinum*, exhibited log₂ fold changes greater than 1. At 65% moisture, seven genera, *Methylobacter*, *Methylomicrobium*, *Methylomarinum*, *Methylotuvimicrobium*, *Methylovulum*, *Methylomonas*, and *Methylocaldum*, exceeded this threshold. The broader enrichment of methanotroph genera at 65% moisture coincided with the highest mean total methanotroph relative abundance (3.90%) and generally greater methane oxidation activity than at 46% moisture. However, methane oxidation rates were not significantly different between the 55% and 65% moisture treatments, indicating that increased methanotroph representation did not necessarily correspond to proportionally greater methane oxidation activity.

The same 18 methanotroph genera were evaluated across the pH treatments (Fig. 5). Compared with the moisture experiment, the pH treatments exhibited a more consistent pattern of genus-level enrichment relative to initial compost. Several genera, including *Methylobacter*, *Methylomicrobium*, *Methylomarinum*, *Methylotuvimicrobium*, and *Methylovulum*, showed positive log₂ fold changes across multiple pH conditions. Particularly pronounced increases were observed for *Methylobacter* and *Methylotuvimicrobium*, which exhibited log₂ fold changes greater than 4 in some treatments, especially at pH 6.8 and under unbuffered conditions. These changes occurred despite the absence of statistically significant differences in total methanotroph relative abundance among pH treatments, suggesting that variation in the representation of individual genera was not necessarily accompanied by changes in the overall proportion of methanotrophs within the microbial community.

In contrast, several other methanotroph genera exhibited relatively small changes or decreases compared with initial compost. Notably, *Methylocaldum* generally showed negative log₂ fold changes across pH treatments, despite remaining among the dominant methanotroph taxa. This suggests that its relative representation decreased during incubation while other methanotroph genera became relatively more abundant. Together, these results indicate that moisture and pH influenced the distribution of methanotroph genera differently. Higher moisture was associated with enrichment across a broader range of methanotroph genera, whereas pH treatments produced more selective shifts in genus-level relative abundance. These patterns are consistent with the community composition analyses, which identified significant differences among pH treatments but not among moisture treatments for the methanotroph-specific community.

### Methane- and nitrogen-cycling gene abundances shifted most strongly under high-moisture conditions

Six marker genes were selected to represent key processes linking methane oxidation and nitrogen cycling: *pmoA* and *mmoX* for methane oxidation, *amoA* for ammonia oxidation, *nirK* and *nirS* for nitrite reduction during denitrification, and *nosZ* for nitrous oxide reduction. Gene abundances were compared with the corresponding initial compost using log2 fold changes, with an absolute log2 fold-change threshold of 1 used to identify changes in abundance (Fig. 6), and read counts for each sample are shown in Fig. S4. At 46% moisture, *mmoX* was the only gene that exceeded the threshold, with a log2 fold change of 1.26, while *nosZ*, *nirK*, and *nirS* decreased relative to initial compost without reaching a twofold change. At 55% moisture, *amoA* and *pmoA* increased more than twofold, and the remaining genes had minimal changes. The largest changes occurred at 65% moisture, where *amoA* and *pmoA* increased by log2 fold changes of 2.12 and 2.21, respectively. The denitrification genes *nosZ*, *nirK*, and *nirS* showed small positive changes at 55% and 65% moisture that remained within the twofold threshold. Enrichment of methane- and ammonia-oxidation genes therefore increased with moisture, whereas the nitrogen-reduction genes changed little in either direction. Taxonomic inspection of the Kaiju assignments showed that reads classified as *amoA* were assigned predominantly to the Nitrosomonadaceae rather than to methanotrophic taxa.

**Figure 6.**
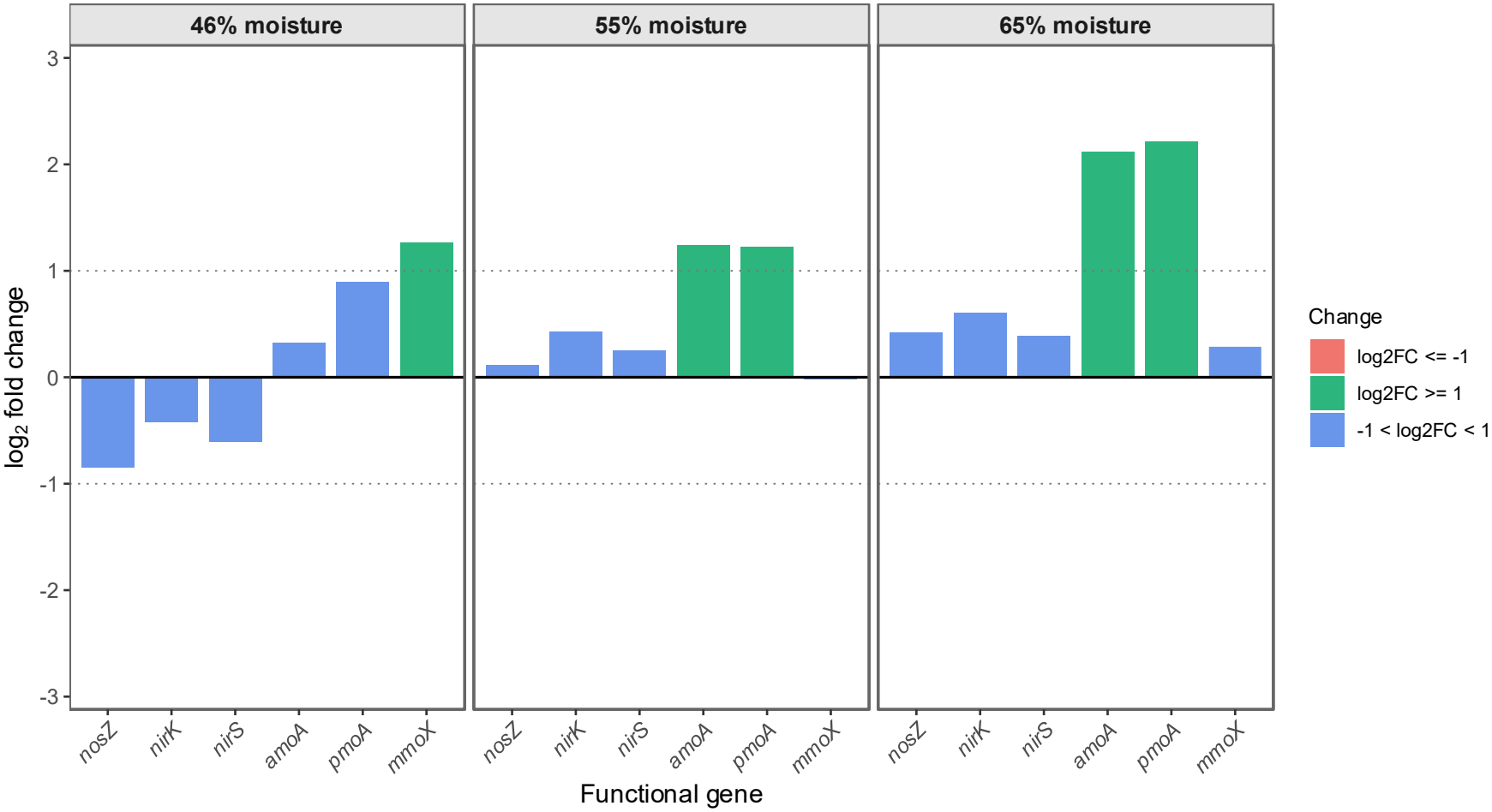
Log2 fold changes in methane-oxidation and nitrogen-cycle genes under different compost moisture conditions. Log₂ fold changes in the relative abundance of six functional genes (*nosZ*, *nirK*, *nirS*, *amoA*, *pmoA*, and *mmoX*) are shown for the 46%, 55%, and 65% moisture treatments relative to initial compost. Gene-specific reads identified using Kaiju were normalized to the total bacterial reads classified by Kraken2 within each sample, and fold changes were calculated using the mean normalized abundances of three biological replicates per treatment (n = 3). Positive values indicate enrichment, whereas negative values indicate depletion relative to initial compost. Green bars represent increases of at least twofold (log₂FC ≥ 1), red bars represent decreases of at least twofold (log₂FC ≤ −1), and blue bars represent changes of less than twofold in either direction (−1 < log₂FC < 1). The solid horizontal line indicates no change (log₂FC = 0), while dotted lines indicate the ±1 log₂ fold-change thresholds.

Correlations between methane monooxygenase genes and nitrogen-cycle genes were evaluated using Spearman correlation analysis of bacterial-read-normalized gene abundances across samples within each experiment (Figs. S5 and S6). In the moisture experiment, *pmoA* was strongly and positively correlated with *amoA* (Spearman’s ρ = 0.93, Benjamini–Hochberg-adjusted *p* < 0.01) and *nirK* (ρ = 0.77, adjusted *p* < 0.05). Positive correlations were also observed between *pmoA* and *nosZ* (ρ = 0.70) and *nirS* (ρ = 0.36), although these were not statistically significant after correction for multiple comparisons. In contrast, *mmoX* showed negative correlations with all four nitrogen-cycle genes (ρ = −0.26 to −0.55), none of which were statistically significant.

In the pH experiment, *pmoA* was positively correlated with *amoA* (ρ = 0.73, adjusted *p* < 0.05), whereas its correlations with *nirK* (ρ = 0.58), *nirS* (ρ = 0.48), and *nosZ* (ρ = 0.21) were not statistically significant. Correlations between *mmoX* and nitrogen-cycle genes were weak and nonsignificant (ρ = −0.20 to 0.13). These findings indicate that *pmoA* abundance was positively associated with *amoA* abundance across both experiments, with an additional significant association between *pmoA* and *nirK* under varying moisture conditions. However, these correlations do not establish direct metabolic interactions between methane oxidation and nitrogen cycling.

## DISCUSSION

This study demonstrates that compost moisture and pH influence greenhouse gas dynamics and microbial community responses in methane-amended batch biofilter incubations in distinct ways. Higher moisture enhanced methane depletion and nitrous oxide accumulation, with the strongest responses observed at 65% moisture. Higher moisture was also associated with increased methanotroph relative abundance, significant shifts in overall microbial community composition, and enrichment of methane- and ammonia-oxidation gene markers, particularly *pmoA*. However, differences in methanotroph community composition among moisture treatments were not statistically significant. The effects of pH on methane oxidation and nitrous oxide accumulation were primarily associated with the acidic treatment (pH 5.2), while differences in methanotroph community composition were observed across pH treatments without significant changes in overall methanotroph relative abundance.

Moisture is a central variable in methane biofiltration because it regulates both microbial activity and gas transport. Methanotrophs require water for cellular activity, nutrient diffusion, and substrate access, but methane oxidation also depends on the movement of methane and oxygen through gas-filled pore space. Previous studies of landfill covers and biofilters have shown that methane oxidation is sensitive to moisture, with low moisture limiting biological activity and excessive moisture restricting oxygen diffusion and gas transport (11, 13, 14). In this study, first-cycle methane depletion was the slowest at 46% moisture and occurred fastest at 65% moisture. Across all six methane injection cycles, methane oxidation rates were substantially higher at both 55% and 65% moisture than at 46% moisture, while the slightly higher rate observed at 55% compared with 65% moisture was not statistically significant.

These results indicate that the 46% treatment was below the moisture range that supported the highest methane oxidation rates under the bottle conditions tested. The faster depletion observed during the sequential methane injection cycles is consistent with stimulation or acclimation of the compost methanotrophic community following methane exposure, thereby reducing the initial lag observed during the first injection cycle. Thus, within the moisture range evaluated here, increasing moisture enhanced methane oxidation without producing an apparent gas-transfer limitation.

The methane oxidation response under higher moisture was accompanied by a numerical increase in methanotroph relative abundance and significant changes in overall microbial community composition. Methanotroph relative abundance increased from approximately 2.06% at 46% moisture to 2.31% at 55% and 3.90% at 65% moisture, although these differences were not statistically significant. Similarly, methanotroph community composition showed moisture-associated variation but did not differ significantly among treatments (PERMANOVA, *p* = 0.060), whereas overall microbial community composition differed significantly (PERMANOVA, *p* = 0.002). Although methanotroph relative abundance was highest at 65% moisture, methane oxidation rate constants were slightly higher at 55%, suggesting that methanotroph relative abundance alone may not fully explain differences in methane oxidation activity. Genus-level fold-change analysis revealed enrichment of several methanotroph genera at 65% moisture, including *Methylocaldum*, *Methylobacter*, *Methylomicrobium*, *Methylotuvimicrobium*, *Methylovulum*, *Methylomarinum*, and *Methylomonas*, indicating that the response was distributed across multiple methane-oxidizing taxa. *Methylocaldum* has previously been associated with methane oxidation in compost and thermotolerant biofilter systems, including compost biofilters enriched under elevated methane concentrations and temperatures (22, 23). Its prominence in the present study may partly reflect the composition of the starting compost, which had undergone an extended thermophilic phase above approximately 57°C during composting and contained comparatively few other abundant methanotrophs. The continued prevalence and enrichment of *Methylocaldum* under higher-moisture conditions may therefore reflect both the initial microbial community and conditions favorable for its persistence or growth during incubation, rather than enrichment attributable solely to moisture treatment.

The pH experiment demonstrated that methane oxidation occurred across all treatments, although the acidic treatment (pH 5.2) exhibited the clearest reduction in methane oxidation activity. Methane persisted longest during the first injection cycle at pH 5.2, whereas depletion occurred more rapidly at pH 6.8, pH 7.8, and under unbuffered conditions. Methane oxidation rates were significantly lower at pH 5.2 than at pH 6.8 and under unbuffered conditions, while the remaining pairwise comparisons were not statistically significant. Acidification has previously been shown to reduce methane biofilter performance by suppressing methane oxidation and altering methanotroph community composition (12). The present findings are consistent with this pattern, although the pH range investigated (5.2–7.8) did not include strongly acidic or strongly alkaline conditions. Methanotrophs can remain metabolically active across a relatively broad pH range, and several lineages include acid-tolerant or pH-flexible representatives (18). The compost microbial community may therefore have contained methanotrophs capable of maintaining methane oxidation across the investigated pH conditions, despite the reduced activity observed under acidic conditions. Furthermore, the compost matrix may have moderated localized pH changes, allowing methane oxidation to continue even under acidic buffering. Although total methanotroph relative abundance did not differ significantly among pH treatments, methanotroph community composition showed significant treatment-associated differences (PERMANOVA, *p* = 0.028), suggesting that pH influenced the relative representation of individual methanotroph taxa rather than their overall abundance. The unbuffered treatment exhibited the highest mean methanotroph relative abundance (3.32%), compared with 2.42% at buffered pH 6.8. Although this difference was not statistically significant, it raises the possibility that phosphate buffer addition or associated changes in ionic strength and nutrient availability influenced methanotroph community responses independently of pH.

A key finding of this study was that improved methane oxidation under high moisture coincided with greater nitrous oxide accumulation. This pattern suggests that conditions favoring methane oxidation also altered nitrogen transformations contributing to nitrous oxide accumulation. In soils and porous organic media, nitrous oxide production is often associated with nitrification under more oxic, lower-moisture conditions and with denitrification under wetter, more oxygen-limited conditions. Therefore, the greater nitrous oxide accumulation at 65% moisture is consistent with the development of more oxygen-limited microsites that could favor denitrification or incomplete nitrous oxide reduction. Methanotrophs and nitrogen-cycling organisms are closely linked through oxygen availability, substrate interactions, and partially overlapping enzyme functions.

Methane monooxygenase can co-oxidize ammonia, and methanotrophic bacteria can contribute to nitrogen oxide production through nitrification-like and denitrification-related pathways (20). In addition, aerobic methane oxidation can support denitrification indirectly by producing methanol and other carbon intermediates that serve as electron donors for denitrification-associated taxa. Some aerobic methanotrophs can also couple methane oxidation with partial denitrification under oxygen-limited conditions, with nitrous oxide accumulating as an end product (21). These mechanisms provide several potential pathways through which the moisture conditions that enhanced methane oxidation could also have promoted nitrous oxide accumulation.

The methane- and nitrogen-cycle gene abundance patterns provide additional evidence of changes in microbial functional potential under higher-moisture conditions. At 65% moisture, *pmoA* and *amoA* showed the greatest enrichment relative to initial compost, with log₂ fold changes exceeding 1, whereas *nirK*, *nirS*, and *nosZ* exhibited smaller positive changes below the twofold threshold. Enrichment of *pmoA* is consistent with greater genetic potential for particulate methane monooxygenase and the observed increase in methane depletion (24). Similarly, the apparent enrichment of *amoA* suggests increased potential for ammonia oxidation (25). Because ammonia monooxygenase and particulate methane monooxygenase are homologous, reads from methanotrophs can be misassigned to *amoA*. However, the *amoA* reads were assigned predominantly to the Nitrosomonadaceae rather than to methanotrophic taxa such as the Methylococcaceae, indicating that the *amoA* signal reflects ammonia-oxidizing bacteria rather than methanotroph *pmoA* sequences. The smaller positive changes in *nirK* and *nirS* suggest modest shifts in the genetic potential for nitrite reduction, while the increase in *nosZ*, which encodes nitrous oxide reductase, suggests a corresponding change in the potential for nitrous oxide reduction (15). Nevertheless, nitrous oxide accumulated most strongly at 65% moisture, indicating that the presence and relative abundance of *nosZ* did not prevent net nitrous oxide accumulation under the incubation conditions. This pattern may reflect differences between functional gene abundance and activity, incomplete denitrification, oxygen-dependent regulation of nitrous oxide reductase, or other environmental constraints on nitrous oxide reduction (15). Because the gene analysis was based on metagenomic classification rather than transcript abundance or enzyme activity, these findings should be interpreted as changes in functional gene representation rather than direct evidence of metabolic activity.

From an engineering perspective, these results highlight a potential tradeoff in methane biofilter operation. Increasing moisture improved methane oxidation performance, but it also increased nitrous oxide accumulation. Because nitrous oxide has a high climate impact relative to carbon dioxide, even small nitrous oxide emissions can offset some of the climate benefits of methane oxidation if production is substantial (10). Compost-based methane biocovers and biofilters are designed to enhance microbial methane oxidation, but recent work has emphasized the need to evaluate whether nitrous oxide generated within compost-based methane oxidation systems reduces net greenhouse gas mitigation benefit (9). The present bottle results suggest that moisture management may be a key operational control for balancing methane mitigation with secondary nitrous oxide accumulation. In this system, both 55% and 65% moisture substantially enhanced methane oxidation relative to 46% moisture. Although methane approached depletion earliest during the first injection cycle at 65% moisture, the measured methane oxidation rate was slightly higher at 55% moisture and did not differ significantly between the two higher-moisture treatments. Nitrous oxide accumulation, however, was greatest at 65% moisture. This suggests that an intermediate moisture range may provide a more favorable balance between methane oxidation and nitrous oxide control, although column-scale or field-scale testing would be needed to identify an operational optimum.

The combined gas and gene-abundance results indicate that moisture influenced methane oxidation performance and the methane- and nitrogen-cycle genetic potential of the compost microbial community. Enrichment of methane- and nitrogen-cycle gene markers at high moisture provides complementary evidence that the microbial community shifted alongside the observed gas responses. However, metagenomic abundance does not demonstrate pathway activity or direct metabolic interactions.

Further work incorporating gene expression, process-rate measurements, and larger-scale biofilter experiments will be needed to determine the mechanisms linking methane oxidation and nitrogen transformations.

## MATERIALS AND METHODS

### Compost source and initial characterization

Finished compost was obtained from Penn State’s Organic Materials Processing and Education Center (OMPEC), which composts food waste from campus dining facilities along with leaves and straw at an approximate mass ratio of 1:0.375:0.075 (wet-weight basis). The compost was used as the inoculum source and methane-oxidizing medium for all batch bottle incubations. Initial compost moisture content was determined gravimetrically to be approximately 46%, and used to calculate the wet compost mass required to provide 15 g dry mass per bottle across all moisture and pH treatments. Compost was homogenized before sampling for bottle setup to reduce variability among replicate bottles.

### Moisture bottle experiment

The moisture experiment evaluated methane oxidation in compost at three different moisture levels (46%, 55%, and 65% on a wet-weight basis). The initial compost moisture content of 46% represents the unamended base-moisture treatment and did not receive additional water. For the 55% and 65% treatments, deionized water was added directly to the compost and mixed thoroughly to reach the target moisture content before sealing the bottles. Three replicate bottles were evaluated per moisture level (Fig. S1). Three additional bottles per moisture level received no methane and served as methane-free controls. These bottles were monitored for the first cycle.

Incubations were conducted in 1 L PYREX® borosilicate glass media bottles (No. 1395, Corning Inc., Corning, NY, USA) sealed with gas-tight caps fitted with 20 mm natural silicone Wheaton Microliter crimp seal septa (DWK Life Sciences, Wertheim, Germany). The actual measured headspace volume used for gas calculations was 1.243 L. Bottles were incubated statically at 35°C. After each methane injection cycle, bottle headspace was allowed to homogenize for 30 min before the initial gas sample was collected.

### pH bottle experiment

A separate pH experiment was conducted using a new batch of compost obtained from OMPEC. Compost was adjusted to 55% moisture with 0.1 M phosphate buffer that had been set to pH 4.0, 6.7, or 10.5 with hydrochloric acid or sodium hydroxide. Compost pH was measured at a 1:2.5 dilution before and after buffer addition. The initial compost pH was 6.8, and the buffered treatments reached pH 5.2, 6.8, and 7.8, representing acidic, near-neutral, and alkaline conditions, respectively (high and low pH did not reach the pH of the added buffer due to the buffering capacity of the compost). An unbuffered treatment received deionized water instead of buffer and remained at about pH 6.8. pH was not measured again during the incubation (Fig. S1).

For each treatment, compost equivalent to 15 g dry mass was added to 1 L glass media bottles. Compost and buffer or water were mixed thoroughly before sealing. Each pH treatment contained three replicate bottles. Bottles were sealed with gas-tight caps fitted with 20 mm natural silicone Wheaton Microliter crimp seal septa and incubated statically at 35°C.

### Methane injection and gas sampling

Each bottle was amended with 10 mL of pure methane using a gas-tight syringe (Series No. 81356, Hamilton Company, Reno, NV, USA). Methane was injected through the septum into the sealed bottle headspace. Based on the measured headspace volume of 1.243 L, each 10 mL methane addition produced an initial methane concentration of approximately 0.8 % (8,000 ppmv). Methane concentrations were monitored over time, and methane was reinjected after concentrations declined to undetectable levels. Every replicate received six methane injections (which constitute the six cycles) over the incubation period. Sampling frequency was increased during periods of rapid methane decline to better estimate methane oxidation rates.

Headspace gas samples were collected through the septa using gas-tight syringes. Bottles were allowed to equilibrate for 30 minutes before time 0 measurement. Each gas measurement consisted of two technical replicate injections, which were averaged before treatment-level analysis. Between cycles, bottles were opened for 5 minutes in a fume hood to re-equilibrate the headspace with ambient air and then resealed before the next methane addition. Compost moisture was not adjusted or measured during the incubation.

### Gas chromatography

Methane and nitrous oxide were measured using a gas chromatograph (Model 8610C, SRI Instruments, Torrance, CA, USA) equipped with a flame ionization detector (FID), electron capture detector (ECD), methanizer, and dual packed 6′ × 1/8′′ stainless steel (S.S.) HayeSep D columns, and a 3′ × 1/8′′ S.S. HayeSep D precolumn. Nitrogen was used as the carrier gas at a 25 mL/min flow rate, and hydrogen and air were used as FID fuel gases. Methane was quantified using a methanizer-FID detector, while nitrous oxide was quantified using an ECD detector. The gas chromatograph oven temperature was maintained at 101°C, while FID and ECD temperatures were 300°C and 360°C, respectively.

### Gas calculations

Gas concentrations were calculated from instrument response using calibration curves generated from gas standards. Concentrations were reported as parts per million by volume or equivalent percentage. Methane oxidation rates were calculated from the exponential decay phase of headspace methane concentrations after each methane injection. For each bottle, methane concentrations were plotted over time, and the linear portion of the decay curve was identified after natural-log transformation. A linear regression was then fit to ln-transformed methane concentration versus time. The slope of this regression represented the first-order methane decay constant during the exponential phase of methane oxidation. Because methane concentrations decreased over time, slopes were negative; methane decay rates were reported as absolute values and presented as positive rates.

For each methane injection cycle, technical replicate gas measurements were averaged before regression analysis. The exponential decay phase was then identified independently for each bottle, and the resulting bottle-level methane decay constants were used for treatment-level comparisons.

Nitrous oxide production rates were calculated from the slope of the linear portion of the concentration-versus-time curve during each methane injection cycle. Nitrous oxide production rates were reported as ppmv h^−1^. The nitrous oxide offset was calculated for each treatment and cycle as the mass of nitrous oxide accumulated in the headspace divided by the mass of methane oxidized, with both summed across the three replicate bottles and converted to CO_2_ equivalents using 100-year global warming potentials of 273 for nitrous oxide and 27 for non-fossil methane (10). Nitrous oxide accumulated was the difference between the last and first readings of each cycle, and methane oxidized was the difference between the first and last readings. Nitrous oxide dissolved in the compost water was not included.

### DNA extraction and shotgun metagenomic sequencing

After the sixth methane injection cycle, compost was collected from every methane-amended bottle for microbial community analysis. A sample of the initial compost from each experiment was also collected before water or buffer addition, resulting in 10 samples for the moisture experiment and 13 samples for the pH experiment. All samples were stored at −80°C until DNA extraction. DNA was extracted from 0.25 g of compost using the DNeasy PowerSoil Kit (QIAGEN, Venlo, Netherlands) according to the manufacturer’s protocol. DNA concentration was measured using a Qubit Fluorometer (Thermo Fisher Scientific, Waltham, MA, USA) with a dsDNA assay kit. DNA integrity was assessed by electrophoresis on a 0.7% agarose gel.

Library preparation and sequencing were described previously (26). Briefly, Novogene Corporation (Sacramento, CA, USA) constructed shotgun metagenomic libraries using the Library DNA Prep Kit (Illumina) and sequenced them as 150-bp paired-end reads on an Illumina NovaSeq X Plus instrument. Each sample yielded between 26.8 and 49.8 million read pairs, equivalent to 8.1–14.6 Gb. Adapter sequences and low-quality reads were removed by Novogene before data delivery. Quality-filtered reads were taxonomically classified using Kraken2 v2.1.3 with the PlusPF database (July 16, 2025) (27). Bracken v3.0.1 was subsequently used to estimate taxonomic abundances from the Kraken2 classification results (28). Species-level Bracken-estimated read counts were used for downstream relative abundance, genus-level fold-change, and community composition analyses.

Taxonomic abundance data were imported into R v4.3.1 for downstream statistical analysis. Methanotrophs were identified using a curated list of 18 genera based on their reported methane-oxidizing capabilities (*Methylocaldum, Methylobacter, Methylocystis, Methylosinus, Methylomonas, Methylococcus, Methylomicrobium, Methylocapsa, Methylacidiphilum, Methylovulum, Methylotuvimicrobium, Methylothermus, Methylomarinum, Methylomagnum, Methylohalobius, Methylohalomonas, Methyloferula,* and *Methylosarcina*). For each sample, methanotroph relative abundance was calculated by summing species-level Bracken-estimated reads assigned to the selected methanotroph genera and dividing by the total number of classified species-level Bracken-estimated reads. Relative abundances were expressed as percentages and compared among treatments within each experiment using the Kruskal–Wallis test. Initial compost samples were included as reference points in the figures but excluded from treatment-level statistical comparisons.

To investigate changes in individual methanotroph genera, species-level Bracken-estimated read counts were aggregated by genus and normalized to the total classified species-level reads within each sample. Log₂ fold changes were calculated as the ratio of the mean relative abundance of three biological replicates per treatment to the corresponding initial compost reference. A pseudocount of 0.5 estimated reads was added to genus-level counts before normalization for fold-change calculations to avoid undefined ratios when a genus was not detected. Log₂ fold-change thresholds of ≥1 and ≤−1 were used to identify increases and decreases of at least twofold, respectively. These thresholds were used to describe changes in relative abundance rather than to establish statistical significance.

Microbial community composition was evaluated using principal coordinates analysis (PCoA) based on Bray–Curtis dissimilarities calculated from species-level Bracken abundance matrices. Separate analyses were conducted for methanotroph community composition, using only taxa belonging to the curated methanotroph genera, and whole-community composition, using all classified species-level taxa. Moisture and pH experiments were analyzed independently, resulting in four separate ordinations: moisture methanotrophs, pH methanotrophs, moisture whole community, and pH whole community. A Lingoes correction was applied to account for negative eigenvalues in the Bray–Curtis distance matrices. Initial compost samples were included in the ordinations to provide a reference for community composition but were excluded from statistical comparisons among treatments. Differences in microbial community composition were evaluated using permutational multivariate analysis of variance (PERMANOVA) with 9,999 permutations using the adonis2 function in the R package *vegan*. Ordination plots were displayed using consistent axis limits and equal coordinate scaling to facilitate visual comparison among experiments and community subsets.

### Custom gene database construction and annotation

Custom protein databases were constructed to evaluate genes associated with methane oxidation, nitrification, and denitrification. Target genes included particulate methane monooxygenase subunit A (*pmoA*), soluble methane monooxygenase subunit X (*mmoX*), ammonia monooxygenase subunit A (*amoA*), copper-containing nitrite reductase (*nirK*), cytochrome cd1 nitrite reductase (*nirS*), and nitrous oxide reductase (*nosZ*).

Reviewed reference protein sequences for six functional gene targets (*pmoA*, *mmoX*, *amoA*, *nirK*, *nirS*, and *nosZ*) were retrieved from UniProt (June 8, 2026) (29). Only reviewed UniProt entries were considered for custom database construction. Reference sequences were identified using gene names, enzyme names, and curated protein annotations and subsequently screened to remove unrelated proteins, duplicate entries, and sequences with ambiguous or incomplete annotations. Protein sequences were organized by functional gene target and used to construct six separate protein reference databases for downstream classification.

Quality-filtered metagenomic reads were screened against the gene-specific protein databases using Kaiju v1.10.1 (30). Kaiju was run in greedy mode with default classification parameters, including a maximum of three mismatches, a minimum match length of 11 amino acids, a minimum match score of 65, and an E-value threshold of 0.01. Low-complexity sequence filtering was enabled using the SEG algorithm. Each sample was classified separately against the six reference databases, and reads classified as matching a target database were counted to estimate the abundance of the corresponding functional gene marker. Gene-specific read counts were normalized to the total number of bacterial reads assigned by Kraken2 within each sample and expressed as reads per million bacterial reads. For each gene, normalized abundances were averaged across the three biological replicates within each treatment and compared with the corresponding initial compost sample using log₂ fold changes. An absolute log₂ fold-change threshold of 1 was used to identify changes of at least twofold. Taxonomic assignments associated with the classified reads were also examined to evaluate the organisms represented within each functional gene dataset.

KronaTools v2.8.1 was used to visualize Kaiju taxonomic classification outputs (31). Kaiju output files were converted to Krona-compatible format and imported into Krona to generate interactive hierarchical taxonomic plots. Krona visualizations were used to inspect the taxonomic composition of reads assigned to custom methane-oxidation, nitrification, and denitrification gene databases and to identify dominant taxa contributing to gene signals.

Functional gene abundance data obtained from Kaiju classifications were evaluated alongside genus-level taxonomic profiles generated using Kraken2 and Bracken to characterize potential relationships between microbial community composition and methane- and nitrogen-cycling functional potential. Gene-specific read counts were normalized to the total number of bacterial reads classified by Kraken2 within each sample. Spearman rank correlations were calculated between the normalized abundances of the methane monooxygenase genes *pmoA* and *mmoX* and the nitrogen-cycle genes *amoA*, *nirK*, *nirS*, and *nosZ*. Correlations were calculated separately for the moisture experiment (n = 10) and pH experiment (n = 13), including the corresponding initial compost samples. Statistical significance was assessed using two-sided tests, and p-values were adjusted using the Benjamini–Hochberg method across the eight gene-pair comparisons within each experiment. Adjusted p-values below 0.05 were considered statistically significant.

### Statistical analysis

Statistical analyses were performed in R version 4.3.1. Methane oxidation rate constants and nitrous oxide accumulation rates were calculated separately for each biological replicate during each of the six sequential methane injection cycles, yielding 18 observations per treatment (three bottles × six cycles). Technical replicate gas measurements were averaged before statistical analysis. Treatment effects on gas response variables were evaluated using Kruskal–Wallis rank-sum tests, followed by Dunn’s post hoc tests for pairwise comparisons when the overall treatment effect was significant. Two-sided p-values were reported for Dunn’s tests, with p < 0.05 considered statistically significant. Nonparametric tests were selected because of the limited number of biological replicates and the potential for nonnormally distributed response variables.

Gas concentrations in the figures are means and standard errors of three replicate bottles. Figures were generated in R using gas concentration data, genus-level abundance tables, and treatment metadata.

### Data availability

Raw shotgun metagenomic reads have been deposited in the NCBI Sequence Read Archive under BioProject <u>PRJNA1504349</u> with run accessions SRR39904525–SRR39904547. Processed GC datasets (time series of CH_4_ and N_2_O) and derived rate calculations are archived at Penn State ScholarSphere (DOI: 10.26207/kpg5-yw10) (32). Additional materials are provided in the Supplementary Information.

## ACKNOWLEDGEMENTS

This work was supported by the Agriculture and Food Research Initiative, project award #2022-67022-37610, by the Northeast Sun Grant Center of Excellence, contract #2020-38502-32916, and by Multistate Research and Hatch Appropriations under Projects #PEN04848 and Accession #7005952, #PEN04876 and Accession #7005757, from the U.S. Department of Agriculture’s National Institute of Food and Agriculture. Any opinions, findings, conclusions, or recommendations expressed in this publication are those of the author(s) and should not be construed to represent any official USDA or U.S. Government determination or policy.

Authors’ contributions are as follows: Johannes Ali, Conceptualization, Data curation, Formal analysis, Investigation, Methodology, Visualization, Writing-original draft, Writing-review and editing | Camila González, Conceptualization, Investigation, Methodology, Writing-review and editing | Verónica Román-Reyna, Formal analysis, Resources, Supervision, Writing-review and editing | Juliana Vasco-Correa, Conceptualization, Funding acquisition, Project administration, Resources, Supervision, Writing-original draft, Writing-review and editing.

