## Supplementary Information for "Moisture and pH govern methane oxidation and nitrous oxide emission in compost biofiltration"


**Table S1.** Dunn test results for methane oxidation rates in the moisture experiment

| Comparison | Z score | *p* value |
|---|---|---|
| 46% vs. 55% moisture | −3.580 | 0.0003 |
| 46% vs. 65% moisture | −2.203 | 0.0275 |
| 55% vs. 65% moisture | 1.377 | 0.1684 |

**Table S2.** Methane oxidation rate constants ($h^{-1}$) determined from six sequential methane injection cycles in triplicate compost incubation bottles at three moisture levels (46%, 55%, and 65%).

| Moisture (%) | Injection cycle | Bottle 1 ($h^{-1}$) | Bottle 2 ($h^{-1}$) | Bottle 3 ($h^{-1}$) |
|---|---|---|---|---|
| 46 | 1 | 0.0576 | 0.0193 | 0.0368 |
| | 2 | 0.1494 | 0.0306 | 0.0541 |
| | 3 | 0.0820 | 0.0484 | 0.0686 |
| | 4 | 0.0804 | 0.0509 | 0.0433 |
| | 5 | 0.2715 | 0.0437 | 0.0829 |
| | 6 | 0.1018 | 0.0564 | 0.0804 |
| 55 | 1 | 0.0585 | 0.0527 | 0.0649 |
| | 2 | 0.5556 | 0.0705 | 0.0523 |
| | 3 | 0.2153 | 0.1310 | 0.1117 |
| | 4 | 0.2017 | 0.4299 | 0.1515 |
| | 5 | 0.1241 | 0.1649 | 0.2620 |
| | 6 | 0.2109 | 0.2059 | 0.2236 |
| 65 | 1 | 0.0108 | 0.0244 | 0.0332 |
| | 2 | 0.1179 | 0.0889 | 0.0995 |
| | 3 | 0.1011 | 0.0953 | 0.1285 |
| | 4 | 0.2305 | 0.1430 | 0.1393 |
| | 5 | 0.1791 | 0.1248 | 0.0988 |
| | 6 | 0.1202 | 0.1356 | 0.1557 |

**Table S3.** Dunn test results for nitrous oxide response in the moisture experiment

| Comparison | Z score | *P* value |
|---|---|---|
| 46% vs. 55% moisture | 0.7415 | 0.4583 |
| 46% vs. 65% moisture | −4.7779 | 1.77E-06 |
| 55% vs. 65% moisture | −5.5195 | 3.99E-08 |

**Table S4.** Nitrous oxide production rates (ppm $h^{-1}$) measured across six sequential methane injection cycles in triplicate compost incubation bottles at three initial moisture levels (46%, 55%, and 65%).

| Moisture (%) | Injection cycle | Bottle 1 (ppm $h^{-1}$) | Bottle 2 (ppm $h^{-1}$) | Bottle 3 (ppm $h^{-1}$) |
| --- | --- | --- | --- | --- |
| 46 | 1 | 0.2767 | 0.2141 | 0.2591 |
| | 2 | 0.2476 | 0.3630 | 0.3602 |
| | 3 | 0.2094 | 0.1796 | 0.2408 |
| | 4 | 0.1077 | 0.4847 | 0.3102 |
| | 5 | 0.0979 | 0.3467 | 0.1028 |
| | 6 | 0.0617 | 0.1909 | 0.0877 |
| 55 | 1 | 0.4713 | 0.5344 | 0.6395 |
| | 2 | 0.1727 | 0.0696 | 0.3967 |
| | 3 | 0.0750 | 0.1306 | 0.1073 |
| | 4 | 0.1117 | 0.0932 | 0.3917 |
| | 5 | 0.0816 | 0.0380 | 0.2300 |
| | 6 | 0.0585 | 0.0554 | 0.2081 |
| 65 | 1 | 1.5839 | 1.4365 | 1.5005 |
| | 2 | 2.2080 | 1.8397 | 1.7241 |
| | 3 | 1.7420 | 1.3654 | 1.5221 |
| | 4 | 1.0350 | 1.1944 | 0.9721 |
| | 5 | 1.5576 | 1.2398 | 1.7500 |
| | 6 | 1.2266 | 1.0643 | 1.6388 |

**Table S5.** Dunn test results for methane oxidation rates in the pH experiment

| Comparison | Z score | *P* value |
| --- | --- | --- |
| pH 5.2 vs. pH 6.8 | -2.2946 | 0.0217 |
| pH 5.2 vs. pH 7.8 | -0.9415 | 0.3464 |
| pH 5.2 vs. unbuffered | -2.8636 | 0.0042 |
| pH 6.8 vs. pH 7.8 | 1.3728 | 0.1698 |
| pH 6.8 vs unbuffered | -0.5774 | 0.5636 |
| pH 7.8 vs unbuffered | -1.9502 | 0.0511 |

**Table S6.** First-order methane oxidation rate constants ($h^{-1}$) determined from natural logarithmic regression of methane concentrations over time across six sequential methane injection cycles in triplicate compost incubation bottles at pH 5.2, 6.8, and 7.8, and under unbuffered conditions. Values represent individual biological replicates.

| pH treatment | Injection cycle | Bottle 1 ($h^{-1}$) | Bottle 2 ($h^{-1}$) | Bottle 3 ($h^{-1}$) |
|---|---|---|---|---|
| 5.2 | 1 | 0.0279 | 0.0242 | 0.0276 |
| | 2 | 0.1269 | 0.1292 | 0.0748 |
| | 3 | 0.0451 | 0.0725 | 0.0279 |
| | 4 | 0.0981 | 0.1384 | 0.0479 |
| | 5 | 0.1034 | 0.0845 | 0.1156 |
| | 6 | 0.1280 | 0.1262 | 0.1448 |
| 6.8 | 1 | 0.0774 | 0.0599 | 0.0235 |
| | 2 | 0.0873 | 0.0753 | 0.1676 |
| | 3 | 0.0794 | 0.1317 | 0.0900 |
| | 4 | 0.1287 | 0.2910 | 0.1458 |
| | 5 | 0.1681 | 0.3191 | 0.1278 |
| | 6 | 0.1674 | 0.2554 | 0.1269 |
| 7.8 | 1 | 0.0861 | 0.0299 | 0.1041 |
| | 2 | 0.1478 | 0.1112 | 0.1398 |
| | 3 | 0.0573 | 0.0412 | 0.0665 |
| | 4 | 0.0815 | 0.0693 | 0.1172 |
| | 5 | 0.0976 | 0.0495 | 0.1177 |
| | 6 | 0.3274 | 0.1340 | 0.2010 |
| Unbuffered | 1 | 0.0440 | 0.0537 | 0.0391 |
| | 2 | 0.1722 | 0.1538 | 0.2243 |
| | 3 | 0.1490 | 0.0682 | 0.1674 |
| | 4 | 0.1907 | 0.1172 | 0.1112 |
| | 5 | 0.2356 | 0.1253 | 0.1713 |
| | 6 | 0.2970 | 0.1566 | 0.1651 |

**Table S7.** Dunn test results for nitrous oxide response in the pH experiment

| **Comparison** | **Z score** | ***p* value** |
| --- | --- | --- |
| pH 5.2 vs pH 6.8 | 3.3845 | 0.0007 |
| pH 5.2 vs 7.8 | 2.5165 | 0.0118 |
| pH 5.2 vs unbuffered | 3.1456 | 0.0016 |
| pH 6.8 vs pH 7.8 | -0.8680 | 0.3853 |
| pH 6.8 vs unbuffered | -0.2389 | 0.811 |
| pH 7.8 vs unbuffered | 0.6291 | 0.5292 |

**Table S8.** Nitrous oxide production rates (ppm $h^{-1}$) measured across six sequential methane injection cycles in triplicate compost incubation bottles under three pH treatments (5.2, 6.8, and 7.8) and unbuffered conditions. Values represent individual biological replicates.

| **pH treatment** | **Injection cycle** | **Bottle 1 (ppm $h^{-1}$)** | **Bottle 2 (ppm $h^{-1}$)** | **Bottle 3 (ppm $h^{-1}$)** |
| --- | --- | --- | --- | --- |
| 5.2 | 1 | 2.3248 | 2.9476 | 2.2523 |
| | 2 | 0.8714 | 0.9434 | 1.3998 |
| | 3 | 1.0082 | 1.5109 | 1.0218 |
| | 4 | 0.8770 | 2.1501 | 3.0968 |
| | 5 | 0.8556 | 1.0455 | 0.8919 |
| | 6 | 0.7583 | 1.3649 | 1.1136 |
| 6.8 | 1 | 2.6630 | 1.7111 | 0.9763 |
| | 2 | 1.6263 | 0.7335 | 0.7595 |
| | 3 | 1.0175 | 0.4338 | 0.3122 |
| | 4 | 0.3890 | 0.2868 | 0.3189 |
| | 5 | 0.4721 | 0.4313 | 0.1917 |
| | 6 | 0.3760 | 0.2110 | 0.1310 |
| 7.8 | 1 | 2.3894 | 3.0647 | 2.0960 |
| | 2 | 0.7346 | 0.8747 | 0.6573 |
| | 3 | 0.6865 | 1.4097 | 0.8964 |
| | 4 | 0.5008 | 1.0054 | 0.5521 |
| | 5 | 0.3008 | 0.3380 | 0.2908 |
| | 6 | 0.2243 | 0.1436 | 0.7340 |
| Unbuffered | 1 | 2.4632 | 3.0559 | 2.8758 |
| | 2 | 0.5697 | 2.2054 | 0.7973 |
| | 3 | 0.1878 | 1.1375 | 0.7159 |
| | 4 | 0.1166 | 0.5831 | 0.5248 |
| | 5 | 0.1220 | 0.4794 | 0.1818 |
| | 6 | 0.1269 | 0.4276 | 0.2451 |

**Table S9.** Nitrous oxide accumulated as a percentage of methane oxidized, in $CO_2$ equivalents, pooled across the three bottles of each treatment

| Treatment | Cycle 1 | Cycle 2 | Cycle 3 | Cycle 4 | Cycle 5 | Cycle 6 | All cycles |
|---|---|---|---|---|---|---|---|
| 46% moisture | 19.3% | 11.9% | 5.2% | 5.9% | 4.4% | 1.3% | 8.0% |
| 55% moisture | 23.8% | 6.6% | 1.8% | 1.7% | 1.1% | 0.6% | 6.4% |
| 65% moisture | 34.6% | 28.7% | 18.7% | 10.8% | 8.9% | 6.7% | 18.0% |
| pH 5.2 | 31.0% | 10.6% | 13.3% | 9.2% | 4.2% | 6.6% | 12.4% |
| pH 6.8 | 26.4% | 8.6% | 5.3% | 1.8% | 2.4% | 1.9% | 7.1% |
| pH 7.8 | 35.0% | 8.3% | 6.7% | 2.9% | 1.4% | 2.4% | 8.3% |
| Unbuffered | 31.5% | 5.4% | 8.9% | 1.2% | 1.4% | 1.4% | 7.7% |

**Table S10.** Total, classified, and methanotroph read pairs for the moisture bottle experiment

| Sample | Group | Total reads | Total classified reads | Total methanotroph reads | Methanotroph relative abundance (% of classified reads) |
|---|---|---|---|---|---|
| Pre1-L1 | Initial compost | 47,778,513 | 24,126,155 | 383,661 | 1.59 |
| E41-L5 | 46% moisture | 27,002,946 | 14,496,620 | 275,272 | 1.90 |
| E42-L5 | 46% moisture | 30,274,355 | 17,065,953 | 341,471 | 2.00 |
| E43-L5 | 46% moisture | 28,076,015 | 15,330,678 | 351,265 | 2.29 |
| E51-L5 | 55% moisture | 30,794,160 | 14,624,395 | 173,933 | 1.19 |
| E52-L5 | 55% moisture | 29,123,328 | 13,994,093 | 384,394 | 2.75 |
| E53-L3 | 55% moisture | 39,466,587 | 18,370,248 | 552,075 | 3.01 |
| E61-L5 | 65% moisture | 36,937,536 | 16,660,139 | 444,610 | 2.67 |
| E62-L5 | 65% moisture | 38,264,899 | 18,113,105 | 611,617 | 3.38 |
| E63-L5 | 65% moisture | 48,750,033 | 22,509,763 | 1,273,329 | 5.66 |

**Table S11.** Total, classified, and methanotroph read pairs for the pH bottle experiment

| Sample | Group | Total reads | Total classified reads | Total methanotroph reads | Methanotroph relative abundance (% of classified reads) |
|---|---|---|---|---|---|
| PHC1-L5 | Initial compost | 31,659,324 | 15,418,650 | 385,720 | 2.50 |
| PHF1-L4 | pH 5.2 | 37,369,464 | 17,649,336 | 634,224 | 3.59 |
| PHF2-L4 | pH 5.2 | 29,866,434 | 14,605,693 | 329,623 | 2.26 |
| PHF3-L4 | pH 5.2 | 28,118,596 | 12,967,244 | 365,430 | 2.82 |
| PHS1-L4 | pH 6.8 | 26,846,457 | 12,666,902 | 334,657 | 2.64 |
| PHS2-L4 | pH 6.8 | 27,555,310 | 12,704,881 | 304,211 | 2.39 |
| PHS3-L5 | pH 6.8 | 30,118,185 | 13,990,349 | 309,627 | 2.21 |
| PHT1-L5 | pH 7.8 | 27,716,212 | 12,270,001 | 262,252 | 2.14 |
| PHT2-L5 | pH 7.8 | 28,736,194 | 13,399,503 | 344,245 | 2.57 |
| PHT3-L5 | pH 7.8 | 33,984,162 | 15,934,293 | 505,938 | 3.18 |
| PHW1-L5 | Unbuffered | 31,215,567 | 14,346,912 | 412,373 | 2.87 |
| PHW2-L5 | Unbuffered | 36,657,886 | 16,684,951 | 612,723 | 3.67 |
| PHW3-L5 | Unbuffered | 33,003,769 | 14,763,330 | 502,113 | 3.40 |

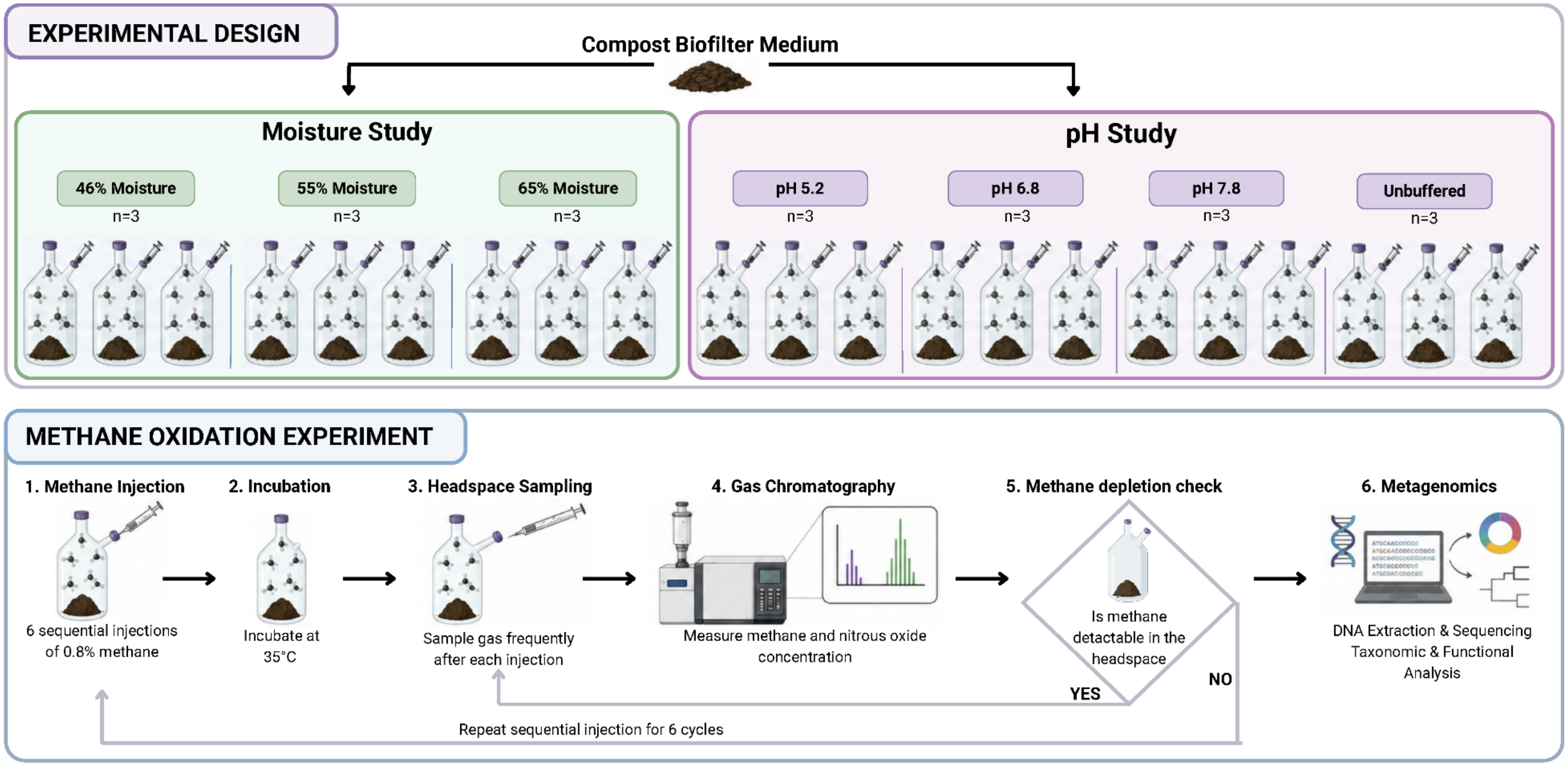


**Figure S1**. Experimental design and workflow of the bottle incubations. Compost was incubated at three moisture contents (46%, 55%, and 65%) in the moisture experiment and at three initial pH values (5.2, 6.8, and 7.8) plus an unbuffered treatment in the pH experiment, with three replicate bottles per treatment. Each bottle received six sequential methane injections of about 0.8% (vol/vol) and was incubated at 35°C. Headspace gas was sampled after each addition and analyzed for methane and nitrous oxide by gas chromatography, and methane was added again once it was no longer detectable. After the sixth cycle, compost from each bottle was used for DNA extraction, shotgun metagenomic sequencing, and taxonomic and functional analysis.

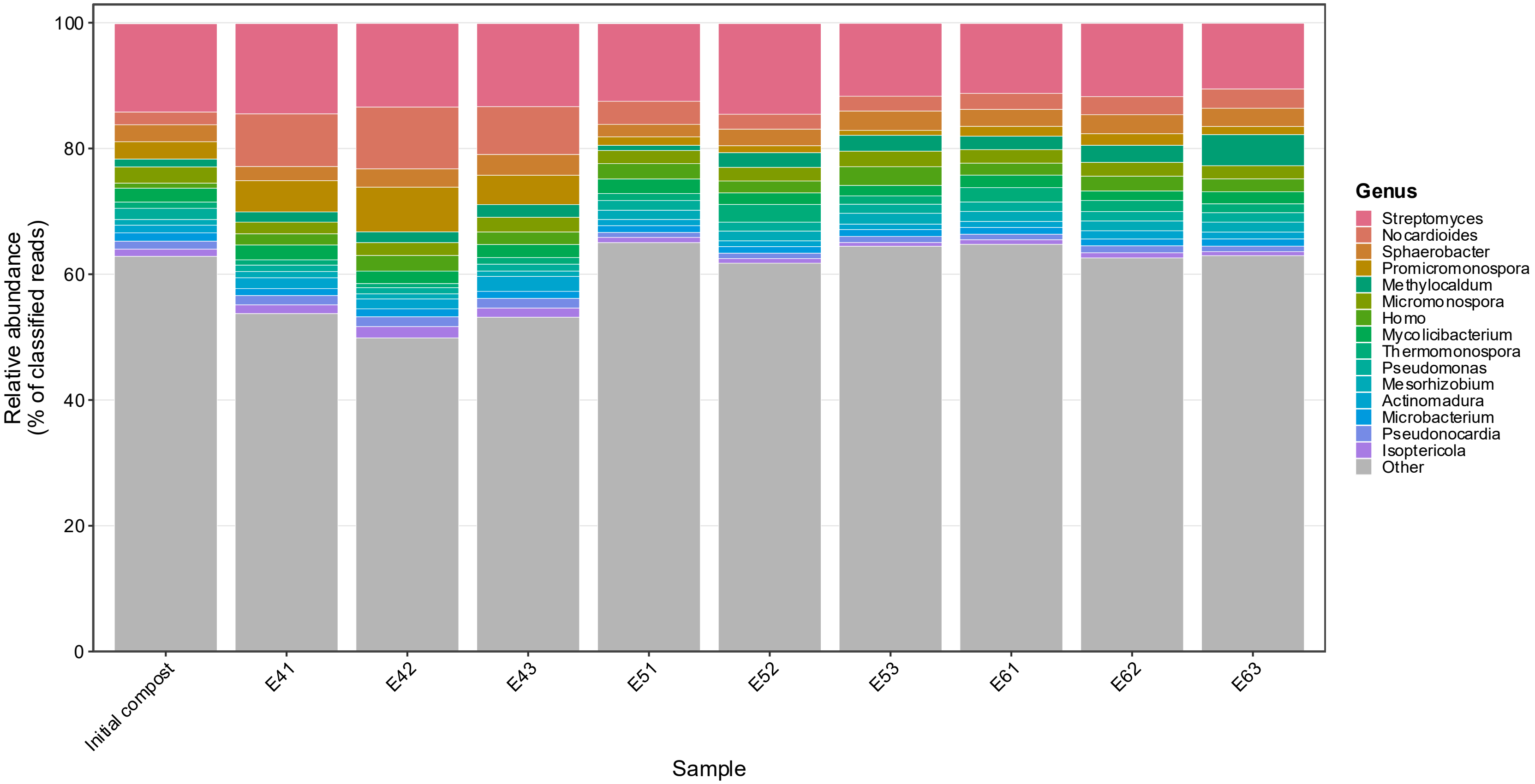


**Figure S2**. Relative abundance of the 15 most abundant genera in the moisture experiment. Bars show each sample as a percentage of classified reads, with all other genera combined as “Other.” Samples are the initial compost (Pre1) and the three replicate bottles at 46% (E41 to E43), 55% (E51 to E53), and 65% (E61 to E63) moisture. *Methylocaldum* was the only methanotroph genus among the 15 most abundant genera. Reads assigned to Homo may include DNA from other vertebrates (from the compost food waste), because the reference database contains no other vertebrate genomes.

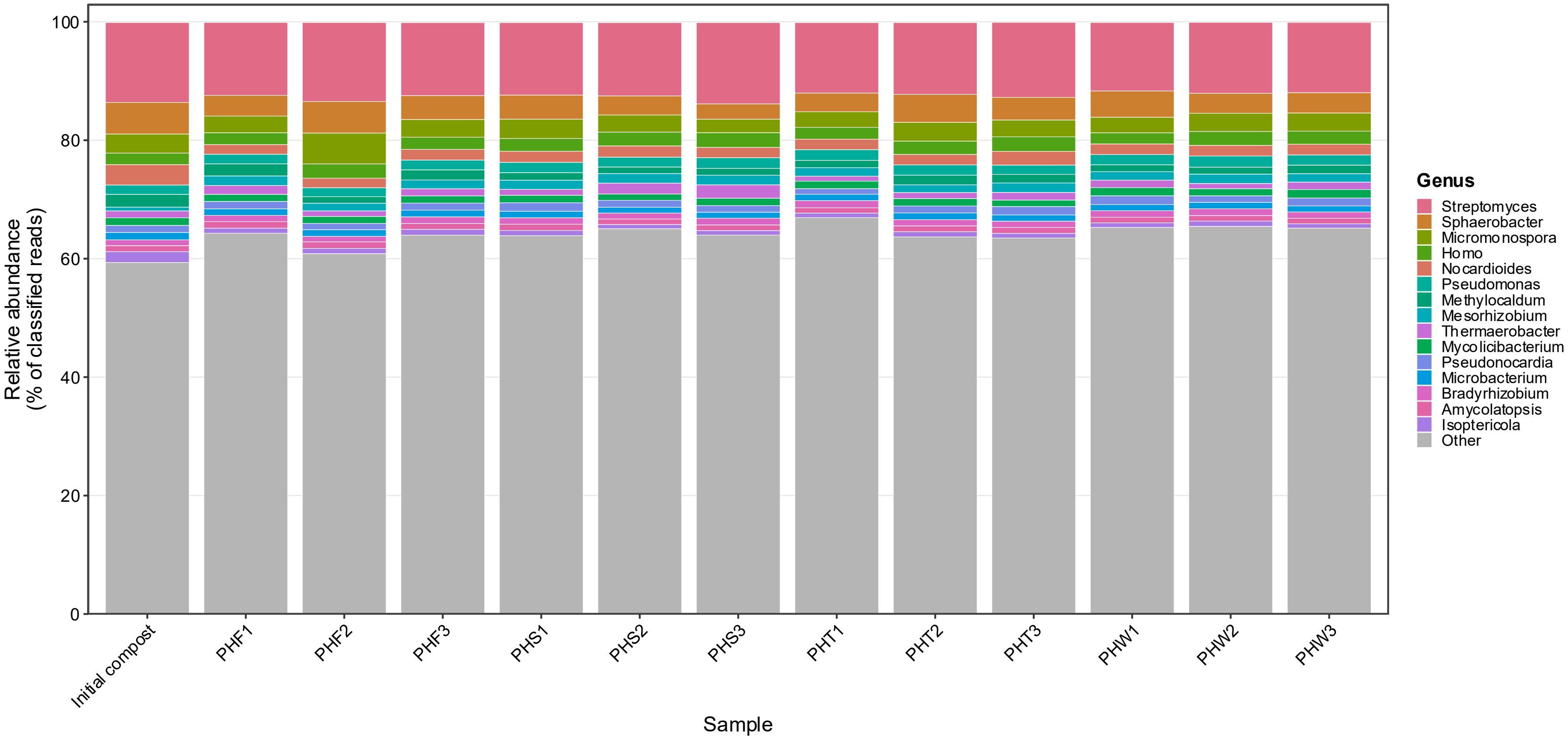


**Figure S3**. Relative abundance of the 15 most abundant genera in the pH experiment. Bars show each sample as a percentage of classified reads, with all other genera combined as “Other.” Samples are the initial compost (PHC1) and the three replicate bottles at pH 5.2 (PHF1 to PHF3), pH 6.8 (PHS1 to PHS3), and pH 7.8 (PHT1 to PHT3) and in the unbuffered treatment (PHW1 to PHW3). Reads assigned to Homo may include DNA from other vertebrates (from the compost food waste), because the reference database contains no other vertebrate genomes.

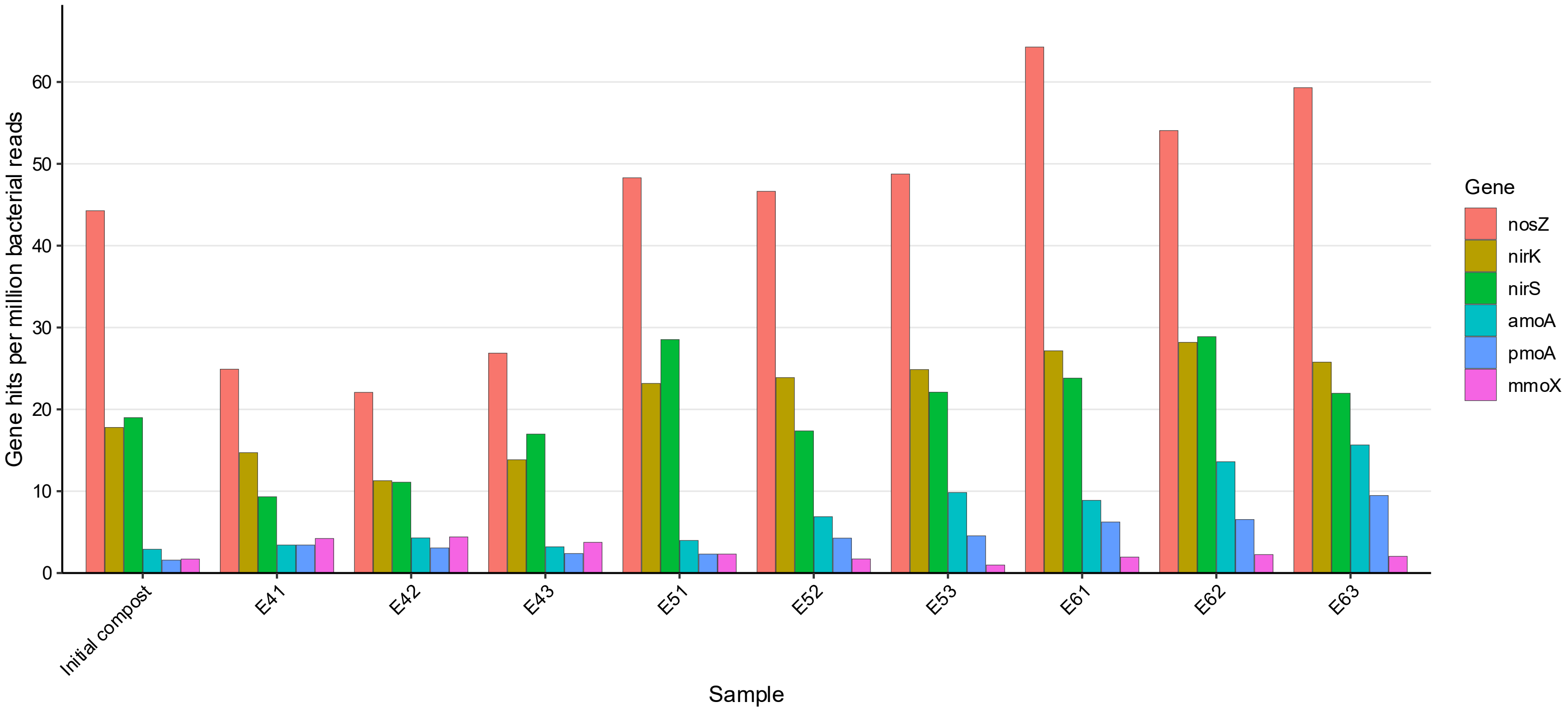


**Figure S4.** Bacterial-normalized abundances of methane oxidation and nitrogen cycling marker genes in the moisture experiment. Bars represent the number of reads classified by Kaiju as *nosZ*, *nirK*, *nirS*, *amoA*, *pmoA*, and *mmoX*, normalized to the total number of bacterial reads identified by Kraken2 and expressed as gene hits per million bacterial reads. The initial compost represents the untreated baseline, while E41–E43, E51–E53, and E61–E63 correspond to the 46%, 55%, and 65% moisture treatments, respectively.

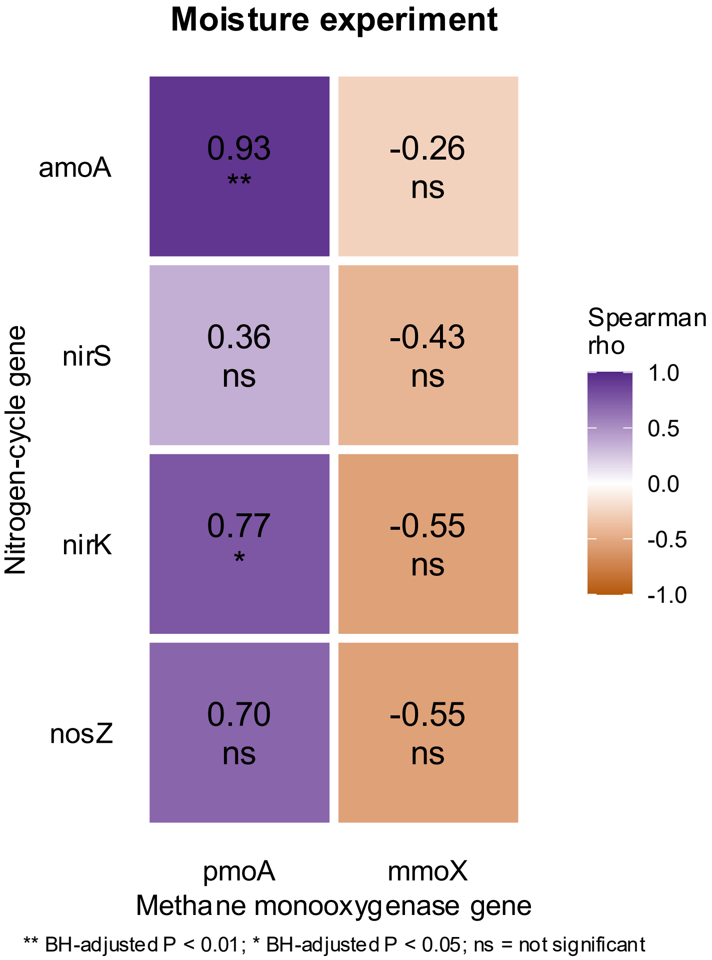


**Figure S5**. Correlations between methane monooxygenase genes and nitrogen cycle genes in the moisture experiment. Values are Spearman correlation coefficients between normalized abundances of *pmoA* or *mmoX* and normalized abundances of *amoA*, *nirS*, *nirK*, and *nosZ* across the 10 samples. Asterisks indicate *p* values adjusted by the Benjamini–Hochberg method, and ns indicates not significant.

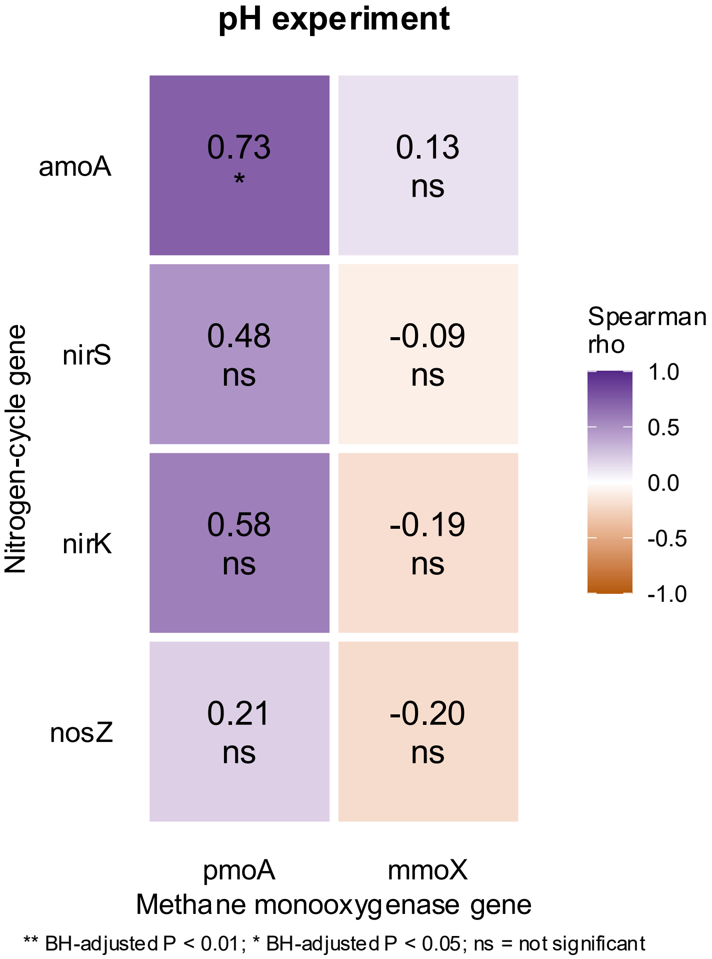


**Figure S6**. Correlations between methane monooxygenase genes and nitrogen cycle genes in the pH experiment. Values are Spearman correlation coefficients across the 13 samples. Symbols are as in Fig. S5.
